# LAG3 couples regulatory T cell synapse mechanics to antigen-specific editing of dendritic cells

**DOI:** 10.64898/2026.12.03.770976

**Authors:** Vishal Singh, Valeria I. Arteaga-Muñiz, Tony Nguyen, Alec Calanche, Mitra P. Maz, Jafar Al Souz, Sohret M. Gokcek, Remy L. Pastierik, Raneem Almhana, Irem Yilmaz, Samantha A. Massien, Claire H. Zeigler, Efe M. Cetin, Olena Kamenyeva, Ethan M. Shevach, Cömert Kural, Munir Akkaya, Billur Akkaya

## Abstract

Regulatory T cells (Tregs) restrict antigen presentation by removing cognate peptide–MHC class II complexes from dendritic cells (DCs), but how antigen recognition becomes productive physical engagement is unclear. Here we identify LAG3 as a regulator of this process. LAG3-deficient Tregs acquired less DC membrane, depleted cognate peptide–MHCII less efficiently and suppressed responder proliferation less effectively, despite retaining prolonged DC association and substantial costimulatory remodeling. Three-dimensional imaging revealed restricted interfaces, while optical trapping showed loss of the antigen-associated mechanical reinforcement observed in wild-type Tregs. Preventing LAG3 cleavage also altered antigen-responsive motility, contact organization and force reinforcement, without generally increasing membrane acquisition. Thus, receptor abundance and contact persistence alone do not predict productive regulatory engagement. These findings connect LAG3 regulation to the geometry, dynamics and mechanics of antigen-directed DC editing, and support a model in which dynamic receptor turnover helps organize the regulatory interface.

## Introduction

Regulatory T cells (Tregs) control immune responses by acting on responding lymphocytes and on the antigen-presenting cells (APCs) that initiate their activation. Through CTLA-4-mediated trans-endocytosis, Tregs remove CD80 and CD86 and reduce the costimulatory capacity of APCs.^1^ We previously showed that antigen-specific Tregs also remove cognate peptide–MHC class II (pMHCII) complexes from dendritic cells (DCs), restricting the antigen available to subsequent T cells of the same specificity.^2^ This ability to edit antigen presentation links the continuing requirement for TCR recognition in mature Treg function^3^ to a lasting change in the APC. How recognition organizes an interface capable of effective antigen removal, however, remains unresolved.

Lymphocyte activation gene 3 (LAG3; CD223) offers a potential connection between antigen recognition and regulation of the APC. Early studies linked LAG3 to Treg suppression and showed that its engagement of MHCII can restrain DC maturation.^4,5^ Its effects on Tregs nevertheless vary with context. LAG3 limited Treg proliferation and function in autoimmune diabetes, whereas more recent work showed that its intracellular region supports Foxp3-positive Treg function by restraining Myc-dependent metabolic programming.^6,7^ These findings suggest that understanding LAG3 in Tregs requires considering both the regulatory cell and the interaction through which it suppresses an immune response.

Several molecular features could connect LAG3 to the physical organization of the regulatory interface. Structural studies locate the MHCII-binding surface within LAG3 D1 and show engagement of the membrane-proximal MHCII α2/β2 region.^8,9^ LAG3 preferentially recognizes conformationally stable pMHCII complexes, linking its ligand recognition to the stability of the antigen-presenting complex.^10,11^ At the T-cell membrane, LAG3 associates with TCR–CD3 and can influence co-receptor-associated Lck; proximity to the TCR contributes to its inhibitory activity.^12,13^ LAG3 therefore combines extracellular interactions that can shape membrane apposition with intracellular functions that modify the response to antigen.

Recent studies link LAG3 to antigen transfer in engineered systems. Ectopic LAG3 expression in conventional T cells can promote MHCII trans-endocytosis and reduce APC antigen presentation,^14^ while experiments with engineered cell pairs show that LAG3–MHCII engagement creates a tight interface favorable for MHCII transfer.^15^ These findings raise a distinct question: how does endogenous LAG3 organize the dynamic contact through which antigen-specific Tregs edit DCs? At this interface, removal of cognate pMHCII and costimulatory ligands changes the signals available to subsequent responding T cells.^1,2^ Treg synapses have distinct signaling organization, and pathways controlling adhesion and contact turnover contribute to regulatory function.^16,17^ Because TCR–pMHC recognition is force sensitive,^18,19^ the strength and organization of cell contact may help determine whether antigen recognition leads to productive membrane engagement and removal.

LAG3 availability is also regulated over time. ADAM10 and ADAM17 cleave its membrane-proximal region, releasing the ectodomain.^20^ Shedding is a physiological mechanism that regulates surface LAG3 availability and T-cell function.^21^ Whether this dynamic receptor regulation controls the physical engagement of Tregs with antigen-bearing DCs remains unresolved.

Here we show that LAG3 regulates how antigen-specific Tregs engage and edit DCs. Using live three-dimensional imaging and optical-tweezer-based single-cell force measurements, we find that LAG3-KO iTregs form less extensive Treg–DC interfaces and show no detectable antigen-associated increase in separation force, despite prolonged DC contacts. These defects accompany reduced cognate pMHCII acquisition and depletion and impaired suppression. Unexpectedly, preventing LAG3 cleavage also alters antigen-responsive contact dynamics and attenuates mechanical reinforcement, despite retaining LAG3 at the cell surface. Together, these findings identify regulated LAG3 availability as a key feature of antigen-responsive Treg–DC engagement and distinguish sustained contact from effective antigen editing.

## Results

### LAG3 promotes DC membrane acquisition by antigen-specific Tregs

We first tested whether LAG3 contributes to the membrane acquisition associated with antigen-specific Treg suppression. Naïve 5CC7 CD4⁺ T cells on wild-type (WT) or LAG3-knockout (KO) backgrounds were differentiated into induced Tregs (iTregs) and cocultured with MCC₈₈–₁₀₃-pulsed DCs labeled with the lipophilic membrane dye PKH-26. Both populations readily contacted DCs, but the outcome of these encounters differed (Fig. 1a; Supplementary Videos 1 and 2). PKH-26 fluorescence increased progressively in WT iTregs during early contact, whereas acquisition by KO iTregs remained lower (Fig. 1b).

**Figure 1.**
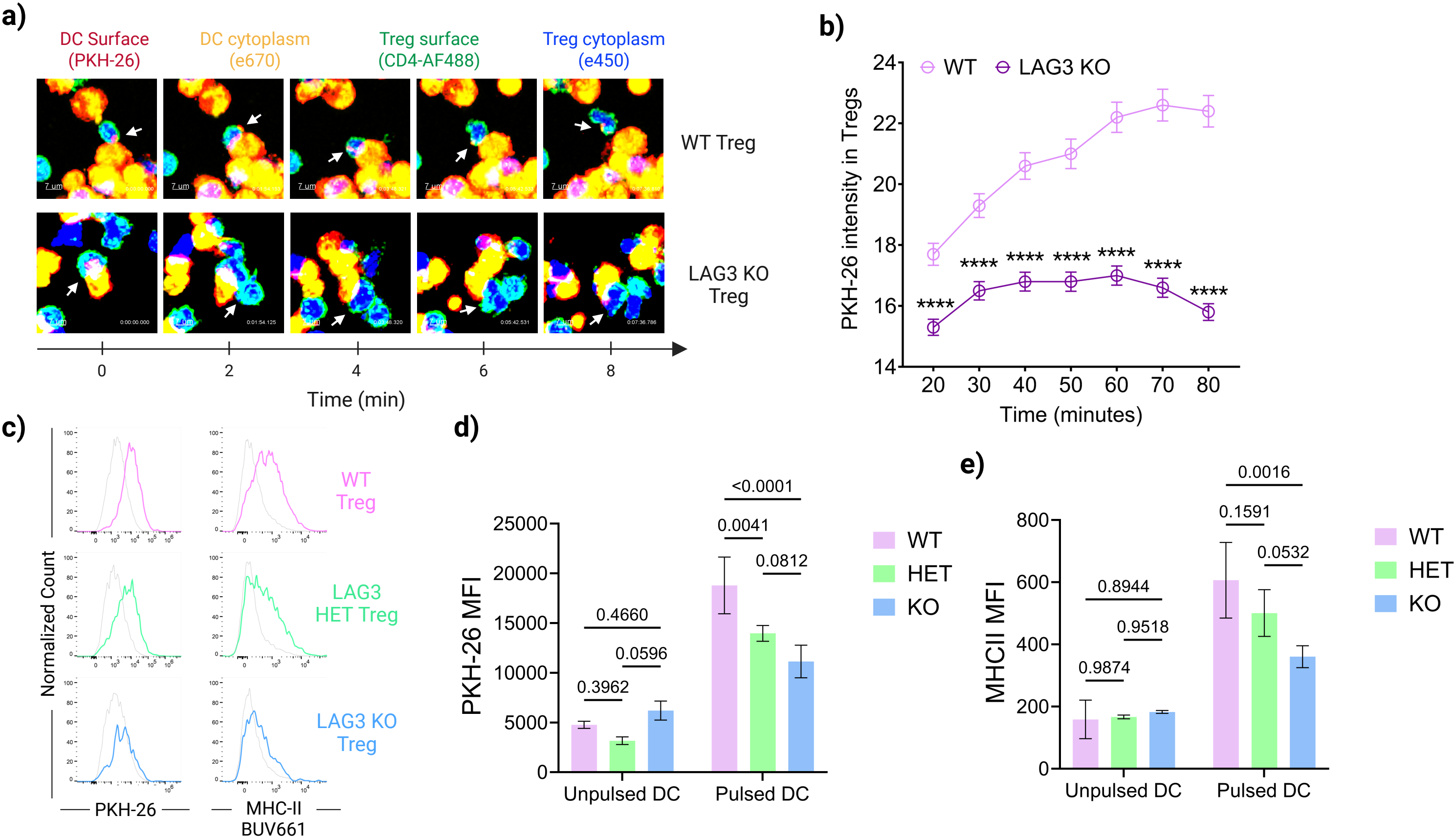
LAG3 promotes acquisition of dendritic-cell membrane and MHCII by antigen-specific iTregs. Naïve CD4⁺ T cells expressing the 5CC7 TCR on LAG3 wild-type (WT), heterozygous (HET) or knockout (KO) backgrounds were differentiated into induced regulatory T cells (iTregs). Freshly isolated splenic CD11c⁺ dendritic cells (DCs) from B10.A × C57BL/6 F1 mice were pulsed with MCC₈₈–₁₀₃ peptide (3 μM), washed and cocultured with T cells at a 1:1 ratio. **(a)** Representative time-lapse confocal images of WT (upper row) and KO (lower row) iTregs interacting with MCC-pulsed DCs. DC membranes were labeled with PKH-26 (red), DC cytoplasm with e670 (orange), Treg surface CD4 with AF488 (green) and Treg cytoplasm with e450 (blue). White arrows identify interacting iTregs. Frames were selected from an 80-min imaging sequence acquired within the first 2 h of coculture; timestamps and the approximately 0–8-min horizontal axis indicate elapsed time within the selected recording. Scale bars, 7 μm. Corresponding recordings are provided in Supplementary Videos 1 and 2. **(b)** PKH-26 fluorescence intensity in WT and KO iTregs at the indicated times within the imaging sequence. Points show mean ± SD. Adjusted *P* < 0.0001 for WT versus KO at all seven time points. **(c)** Representative PKH-26 (left) and total MHCII (right) flow cytometry histograms for WT, HET and KO iTregs after 18 h of coculture. Colored traces denote MCC-pulsed conditions and gray traces denote matched unpulsed controls. **(d,e)** PKH-26 **(d)** and total MHCII **(e)** mean fluorescence intensity (MFI) on iTregs after 18 h with unpulsed or MCC-pulsed DCs. Bars show mean ± SD of triplicate cultures. Experiments were repeated three times. Two-way ANOVA with Šidák’s multiple-comparisons test was used in b and with Tukey’s multiple-comparisons test in d,e. Adjusted *P* values are indicated in d,e; \*\*\*\**P* < 0.0001.

This difference persisted after prolonged coculture. At 18 h, WT iTregs contained more DC-derived PKH-26 and total MHCII than KO iTregs in antigen-pulsed cultures, with heterozygous (HET) cells generally intermediate (Fig. 1c–e). Genotype differences were not detected with unpulsed DCs. The concordant membrane-dye and MHCII phenotypes indicate that LAG3 promotes antigen-associated acquisition of DC surface material.

The acquisition defect occurred despite comparable Foxp3 induction and division during iTreg differentiation, total STAT5 and pSTAT5/STAT5 ratios, and proliferation after antigen-pulsed DC coculture (Supplementary Fig. 1a–c). KO iTregs therefore established DC contacts and retained these differentiation and growth responses while acquiring less DC membrane. To test whether this effect depended on T-cell state, we compared iTregs with activated conventional CD4⁺ T cells (Tcon) generated from corresponding naïve 5CC7 precursors, maintaining the same defined antigen specificity before differentiation. Activated Tcon expressed more LAG3 than iTregs before and after coculture, yet LAG3 deletion increased their early PKH-26 acquisition, opposite to its effect in iTregs (Supplementary Fig. 1d,e). Thus, the influence of LAG3 on membrane acquisition depended on the differentiated T-cell state rather than simply following receptor abundance.

### LAG3 deficiency separates prolonged DC association from extensive interface engagement

We next asked whether the acquisition defect reflected altered Treg behavior during DC encounters. Three-dimensional tracking showed that cognate antigen markedly reduced WT iTreg speed and increased contact duration (Fig. 2a,b). KO iTregs already showed low motility and prolonged association in unpulsed cultures; antigen produced a smaller change in contact duration and no detectable further slowing (Fig. 2a,b). Reduced acquisition therefore could not be explained by an inability to remain associated with DCs. Instead, LAG3 loss weakened the antigen-dependent reorganization of that association.

**Figure 2.**
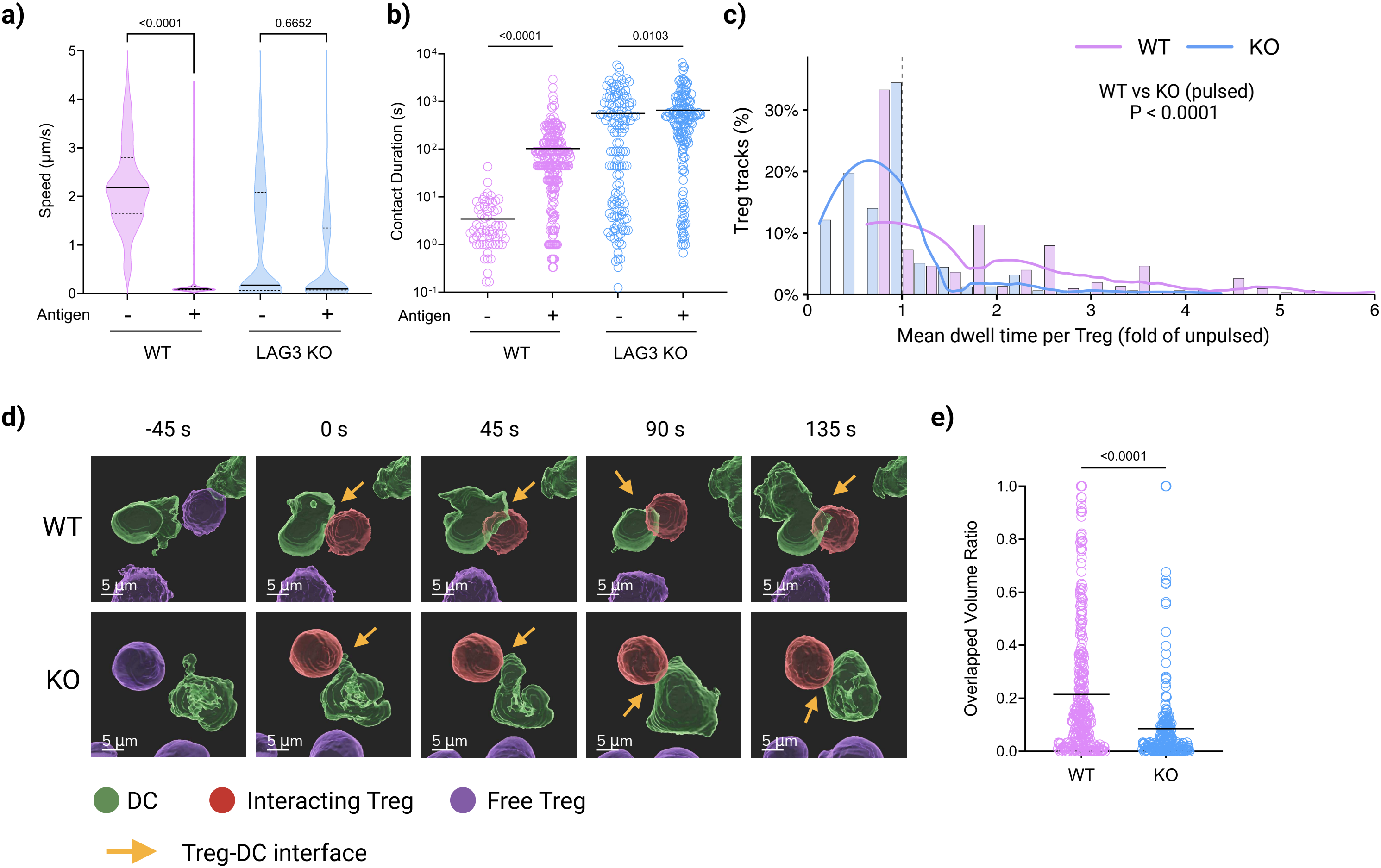
LAG3 regulates antigen-responsive Treg–DC contact dynamics and interface overlap. OT-II WT and LAG3-KO iTregs were cocultured with unpulsed (Ag−) or cognate antigen-pulsed (Ag+) DCs and imaged by three-dimensional time-lapse microscopy at 45 s intervals. **(a)** Distributions of Treg speed under each antigen condition. Solid interior lines indicate medians and dotted lines indicate the 25th and 75th percentiles. **(b)** Imaris-derived contact-duration values, displayed on a logarithmic scale. **(c)** Distributions of mean observed contact-episode dwell time per antigen-pulsed Treg, normalized to the mean of genotype- and imaging-date-matched unpulsed Tregs. Bars denote the percentage of Treg tracks in each bin; curves show LOESS-smoothed binned percentages. The dashed line marks the unpulsed reference value of 1. The analysis includes 301 WT and 157 KO pulsed tracks from two matched imaging dates per genotype. The exploratory two-sided Mann–Whitney U comparison was adjusted across the three genotype pairwise comparisons using the Benjamini–Hochberg procedure (adjusted *P* < 0.0001). **(d)** Representative image sequences aligned to the first detected contact for WT (upper row) and KO (lower row) iTregs. Times are relative to the first interacting frame (0 s); consecutive frames are separated by 45 s. DC surfaces are green, interacting Tregs are red and free Tregs are purple. Yellow arrows identify the Treg–DC interface. Scale bars, 5 μm. Corresponding three-dimensional recordings are provided in Supplementary Videos 3 and 4. **(e)** Overlapped-volume ratio for WT and KO iTregs interacting with antigen-pulsed DCs, calculated for each cell as its mean across interacting frames. Interacting frames were identified by a shortest distance to the DC surface below zero. Contact duration in b and episode dwell time in c are distinct summaries of the tracked contacts. Experiments were repeated three times. One-way ANOVA with Tukey multiple comparisons was used in a,b, and Welch’s t-test was used in e. *P* values are indicated on the plots; ANOVA comparisons are multiplicity-adjusted. In b,e, horizontal lines show means.

To examine individual contact episodes, we calculated the mean observed episode dwell time for each iTreg and normalized it to genotype- and date-matched unpulsed controls. The antigen-pulsed WT distribution extended further above this reference than the KO distribution (Fig. 2c). Within-genotype comparisons likewise showed an antigen-associated shift for WT cells, whereas the KO comparison was not significant (Supplementary Fig. 2).

To examine how these encounters were organized, we aligned surface-reconstructed image sequences to the first detected Treg–DC contact (0 s). WT iTregs formed extensive regions of overlap with DC surfaces, whereas KO interfaces remained more restricted (Fig. 2d; Supplementary Videos 3 and 4). Quantification confirmed a lower overlap between reconstructed cell volumes for KO than WT iTregs interacting with pulsed DCs (Fig. 2e). Together, the imaging and acquisition data show that prolonged DC association can coexist with restricted interface engagement and inefficient membrane transfer.

### LAG3 promotes cognate antigen depletion and suppression despite retained costimulatory remodeling

We next asked whether the altered interaction state affected suppressive function. e450-labeled naïve 5CC7 Tcon were cultured with MCC-presenting DCs and increasing numbers of WT or KO 5CC7 iTregs (Fig. 3a). WT iTregs progressively restrained responder proliferation, whereas KO iTregs remained substantially less suppressive as their proportion increased (Fig. 3b). LAG3 therefore contributed to effective control of a response directed against the antigen recognized by the Tregs themselves.

**Figure 3.**
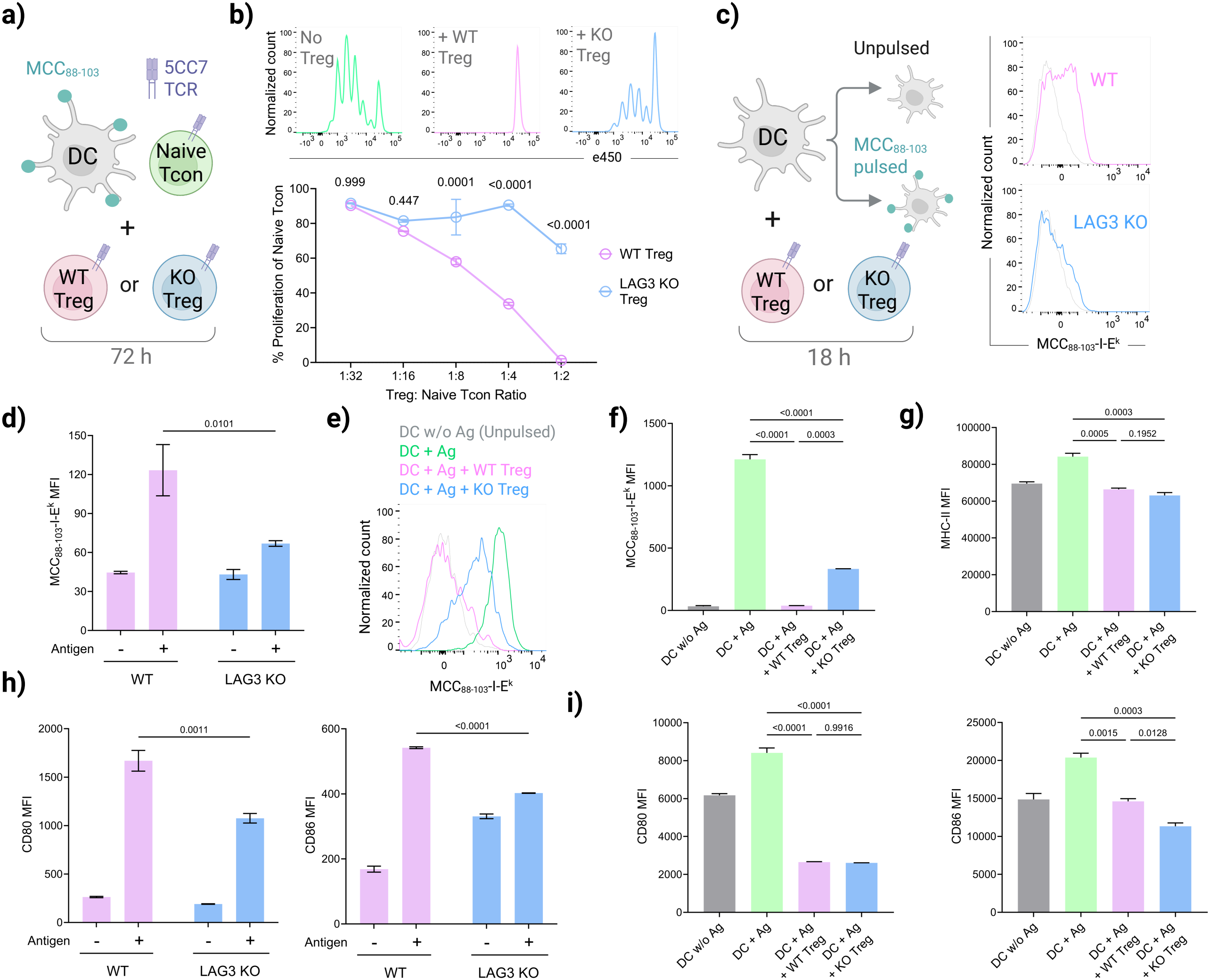
LAG3 supports antigen-specific suppression and removal of cognate pMHCII from DCs. **(a)** Design of the 72-h suppression assay. e450-labeled naïve 5CC7 responder CD4⁺ T cells (Tcon) were cultured with MCC-presenting DCs in the absence or presence of WT or LAG3-KO iTregs. **(b)** Representative responder-cell dye-dilution histograms without Tregs or with WT or KO iTregs (upper panels), and the percentage of responders within the proliferated gate at Treg:Tcon ratios of 1:32, 1:16, 1:8, 1:4 and 1:2 (lower panel). **(c)** Design of the 18-h cognate pMHCII acquisition assay and representative D4 staining of WT and KO iTregs cocultured with unpulsed or MCC₈₈–₁₀₃-pulsed DCs. D4 recognizes MCC₈₈–₁₀₃–I-Eᵏ complex. **(d)** D4 MFI on WT and KO iTregs after the cocultures shown in c. **(e)** Representative D4 histograms of DCs cultured without antigen, with MCC alone, or with MCC plus WT or KO iTregs. **(f)** Residual D4 MFI on DCs under the conditions shown in e. **(g)** Total MHCII MFI on DCs under the same culture conditions. **(h)** CD80 (left) and CD86 (right) MFI acquired by WT and KO iTregs after 18 h with unpulsed or MCC-pulsed DCs. **(i)** CD80 (left) and CD86 (right) MFI remaining on DCs after the indicated 18-h cocultures. Representative acquisition and residual DC histograms are also shown in Supplementary Fig. 3a,b, respectively. Cultures were assayed in triplicate, and experiments were repeated three times. Two-way ANOVA with Šidák multiple comparisons was used in b,d,h and one-way ANOVA with Šidák multiple comparisons was used in f,g,i. Adjusted *P* values are indicated on the plots. Points in b and bars in d,f–i show mean ± SD of triplicate cultures.

We then distinguished cognate antigen from bulk membrane acquisition using D4, an antibody recognizing the cognate MCC₈₈–₁₀₃–I-Eᵏ complex. After 18 h, surface D4 staining was greater on WT than KO iTregs exposed to pulsed DCs (Fig. 3c,d). WT iTregs also depleted DC surface D4 signal more effectively than KO iTregs (Fig. 3e,f). KO cells nevertheless reduced D4 relative to pulsed DCs cultured alone. This partial depletion over prolonged coculture is compatible with the early acquisition deficit, because the effects of repeated encounters can accumulate over 18 h. At this endpoint, DC staining reports the net antigen remaining on the APC, whereas Treg-associated D4 reports complexes still detectable on the Treg surface after acquisition and subsequent processing.

Acquisition of costimulatory ligands by iTregs and depletion of those ligands from DCs gave different readouts. WT iTregs had higher CD80 and CD86 fluorescence after antigen exposure than KO iTregs (Fig. 3h and Supplementary Fig. 3a). Nevertheless, both genotypes reduced DC surface CD80 and CD86: residual DC CD80 was similar, whereas residual CD86 was lower after KO coculture (Fig. 3i and Supplementary Fig. 3b). Total DC MHCII was also comparable after WT and KO cocultures (Fig. 3g). Thus, impaired KO suppression was associated with greater persistence of cognate pMHCII despite retained depletion of costimulatory ligands.

We included WT and KO activated Tcon as controls to determine whether their opposite early PKH-26 phenotype extended to cognate antigen acquisition. At 18 h, LAG3 deficiency reduced T-cell-associated D4 and increased residual DC pMHCII in both conventional and regulatory cultures in a separate experiment (Supplementary Fig. 4b). The greater editing capacity of WT iTregs relative to activated Tcon was consistent with our previous findings,^2^ whereas this advantage was not detected in the KO comparison. Thus, increased early bulk membrane acquisition by KO conventional cells coexisted with reduced cognate pMHCII removal at the later endpoint. In iTregs, LAG3 loss reduced both early membrane acquisition and subsequent antigen editing.

### LAG3 supports antigen-associated mechanical reinforcement of Treg–DC contacts

The restricted KO interface raised a further question: does LAG3 influence resistance to physical separation? We used optical trapping to bring an OT-II T cell into contact with an unpulsed or OVA₃₂₃–₃₃₉-pulsed DC, maintain a brief contact and retract the trapped cell at a controlled velocity. The detachment-associated force increase (ΔF) was calculated as the absolute difference between the selected force peak within the initial 5 s of retraction and the force at retraction onset (Fig. 4a; Supplementary Fig. 4a).

**Figure 4.**
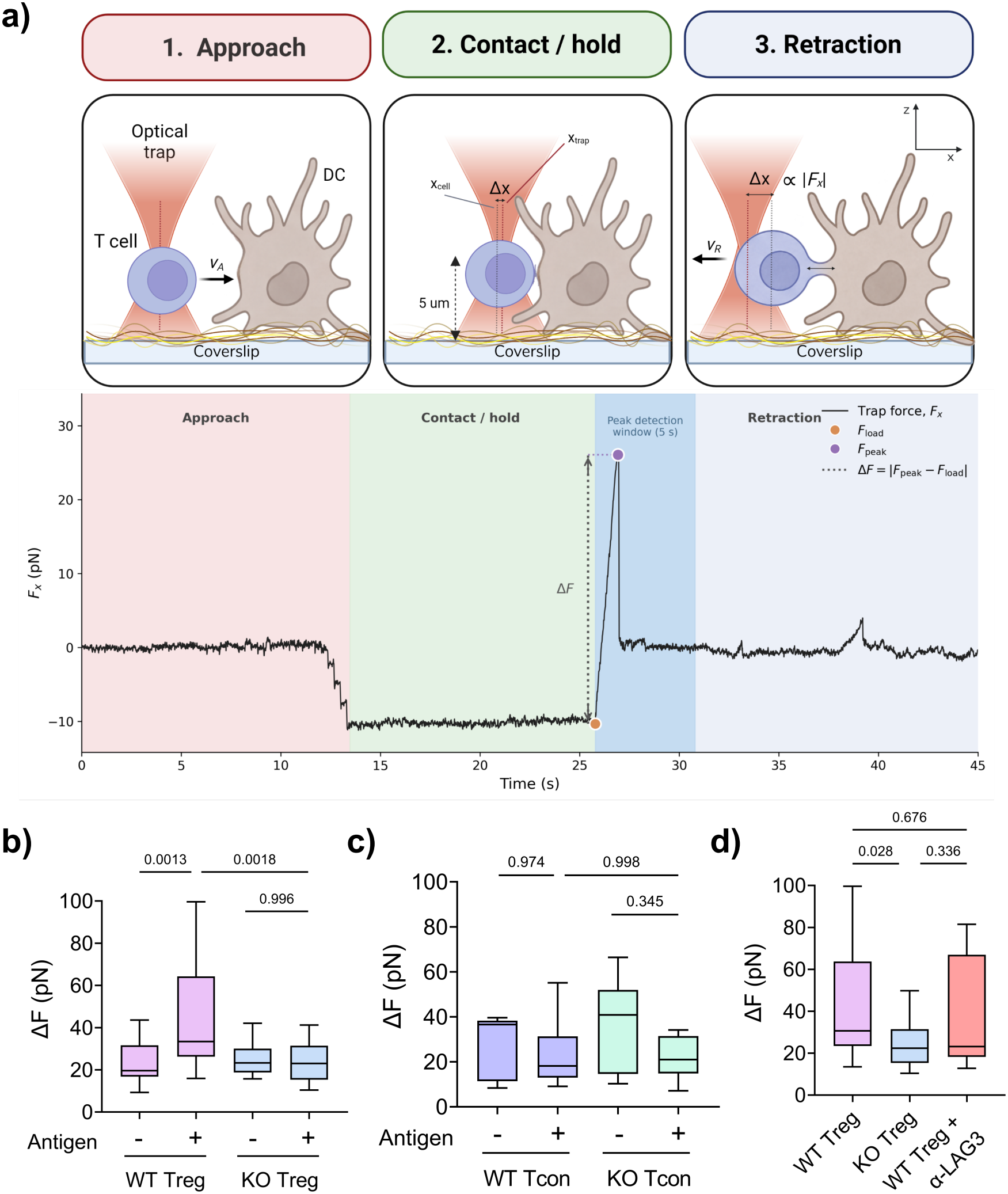
LAG3 supports antigen-associated mechanical reinforcement of Treg–DC contacts. Detachment-associated force increase (ΔF) was measured between OT-II T cells and unpulsed (Ag−) or OVA₃₂₃–₃₃₉-pulsed (Ag+) C57BL/6 splenic DCs using a C-Trap optical-tweezers system. **(a)** Assay schematic showing approach, imposed contact and retraction. A trapped T cell was brought into contact with a DC at 3 μm/s, held for approximately 12 s at a preload of approximately 15 pN, and retracted at 1 μm/s. The illustrative force–time trace defines the force at retraction onset (*F*_load_), the first force peak within the initial 5 s of retraction (*F*_peak_), and the detachment-associated force increase, ΔF = |*F*_peak_ − *F*_load_|. **(b)** Detachment-associated force increase (ΔF) for WT and LAG3-KO iTregs interacting with unpulsed or antigen-pulsed DCs. **(c)** Corresponding measurements for activated Tcon. **(d)** Detachment-associated force increase (ΔF) for WT iTregs, KO iTregs and WT iTregs treated with C9B7W (10 μg/mL) under antigen-pulsed conditions. Antibody-treated cells were preincubated for 30 min, and C9B7W remained present during measurement. Representative measured force traces are shown in Supplementary Fig. 7; optical-trap recordings of the WT and KO iTreg conditions are provided in Supplementary Videos 5–8. Boxes show the median and interquartile range (25th–75th percentiles); whiskers extend from the 10th to the 90th percentile. All plotted measurements were included in the analysis. Optical-trapping experiments were performed in at least two independent experiments. One-way ANOVA with Tukey multiple comparisons was used in b–d. Tukey-adjusted *P* values are indicated on the plots.

WT iTregs showed greater ΔF after contact with antigen-pulsed than unpulsed DCs. This reinforcement was not detected in KO iTregs, whose ΔF values in the pulsed condition were lower than those of WT iTregs (Fig. 4b). Activated Tcon did not show a significant antigen-associated increase or WT–KO difference in the displayed comparisons (Fig. 4c). Representative recordings illustrate cell approach, contact and retraction for WT and KO iTregs under pulsed and unpulsed conditions (Supplementary Videos 5–8).

For optical-trapping measurements, iTregs were preincubated with the anti-LAG3 monoclonal antibody C9B7W (10 μg/mL) for 30 min, and the antibody remained present during force measurement. Treatment did not significantly alter WT Treg interaction force (Fig. 4d). C9B7W has been shown to interfere with LAG3 dimerization and its association with TCR–CD3, whereas effects on LAG3–MHCII binding vary among assay systems.^22–24^ Acute treatment therefore did not reproduce the force phenotype observed after receptor deletion under these conditions. Phosphoflow and immunoblot analyses further revealed distinct proximal signaling profiles in freshly isolated naïve Tcon and splenic Tregs (Supplementary Fig. 4c,d), providing a basis for examining how cell state shapes these divergent responses.

### Preventing LAG3 cleavage alters surface regulation without generally increasing acquisition

We next asked whether retaining LAG3 at the membrane would strengthen regulatory engagement. Noncleavable (NC) LAG3 resists membrane-proximal proteolysis while retaining its cytoplasmic sequence (Fig. 5a).^20,21^ OT-II NC iTregs displayed higher surface LAG3 after differentiation than WT iTregs, whereas naïve cells expressed little LAG3 (Fig. 5b,c; Supplementary Fig. 5a–c). During DC coculture, however, antigen-associated surface upregulation was more pronounced in WT cells, and LAG3 levels in antigen-pulsed cultures were lower on NC than WT iTregs (Fig. 5d,e; Supplementary Fig. 5d). Preventing cleavage therefore altered the regulation of surface LAG3 rather than maintaining a uniform expression advantage throughout the encounter.

**Figure 5.**
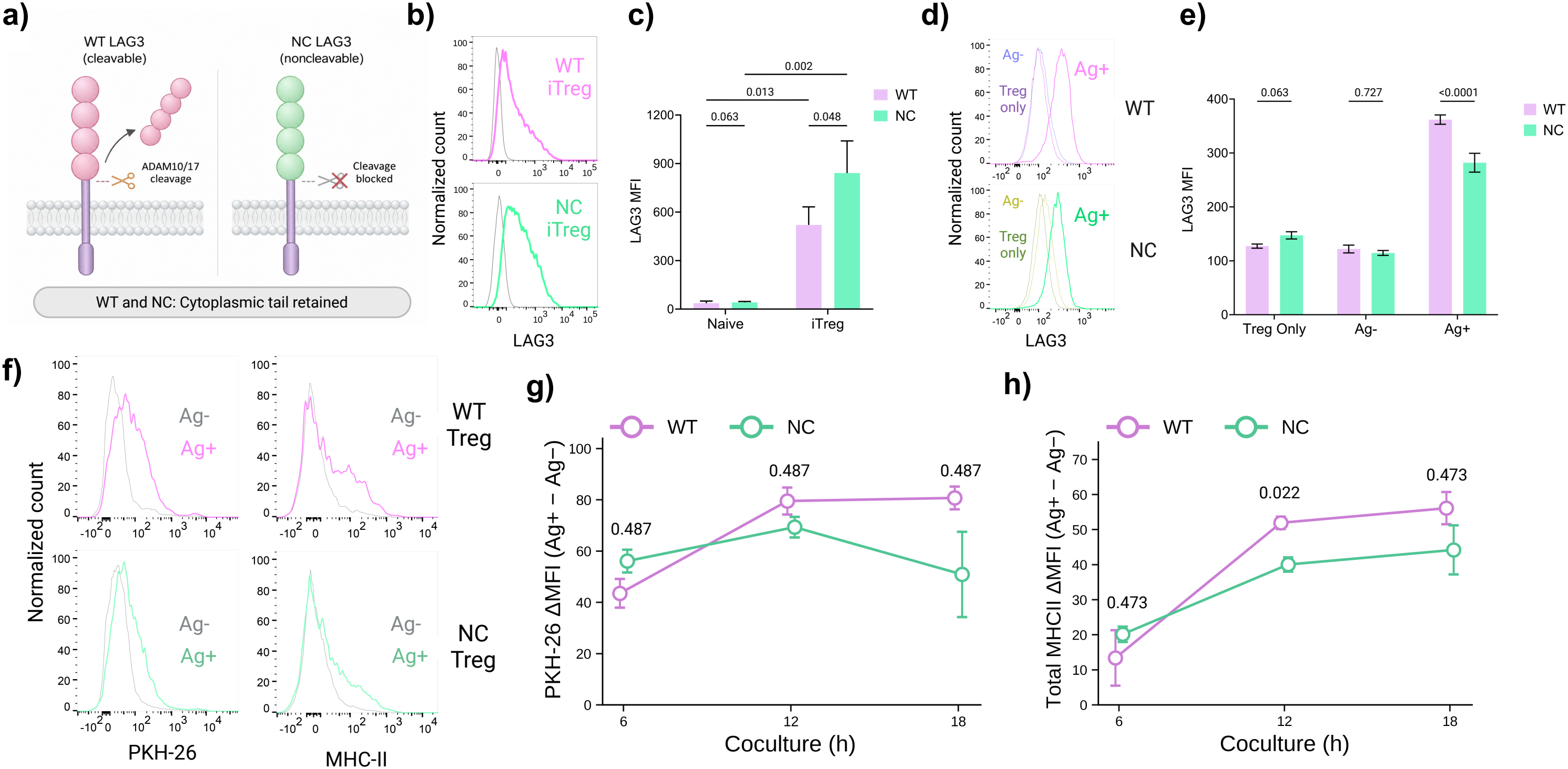
Noncleavable LAG3 alters surface receptor regulation and the antigen-associated increase in acquired MHCII. **(a)** Schematic of cleavable WT LAG3 and cleavage-resistant, noncleavable LAG3 (NC). The extracellular cleavage site is altered in NC LAG3 and the cytoplasmic tail is retained. **(b)** Representative surface LAG3 histograms for differentiated WT and NC iTregs. **(c)** Surface LAG3 MFI on naïve CD4⁺ T cells and differentiated iTregs of each genotype. **(d,e)** Representative LAG3 histograms **(d)** and LAG3 MFI **(e)** for OT-II WT and NC iTregs cultured alone or with unpulsed (Ag−) or antigen-pulsed (Ag+) DCs. **(f)** Representative PKH-26 and total MHCII histograms for WT and NC iTregs cocultured with unpulsed or antigen-pulsed DCs. **(g,h)** Antigen-associated increases in PKH-26 **(g)** and total MHCII **(h)** MFI after 6, 12 and 18 h of coculture. ΔMFI was calculated as the mean of the antigen-pulsed cultures minus the mean of the genotype-, time- and treatment-matched unpulsed cultures. There were three culture tubes per condition, except WT 6-h Ag+ without antibody (n = 2). Points show ΔMFI with propagated SEM, calculated as the square root of the sum of the squared SEMs of the pulsed and unpulsed groups. Genotype contrasts in ΔMFI were assessed using four-group Welch–Satterthwaite contrasts with Holm adjustment across the three time points for each marker. The lower 12-h MHCII increase in NC iTregs occurs despite similar absolute MHCII levels in the antigen-pulsed WT and NC cultures (Supplementary Fig. 5g). Experiments were repeated three times. Bars in c,e show mean ± SD. Two-way ANOVA with uncorrected Fisher’s least significant difference comparisons was used in c and with Šidák multiple comparisons in e. *P* values are indicated on the plots; values in e,g,h are multiplicity-adjusted.

Both populations acquired DC membrane and total MHCII (Fig. 5f; Supplementary Fig. 5e–f). To distinguish antigen-associated acquisition from the unpulsed baseline, we calculated ΔMFI = MFI(Ag+) − MFI(Ag−) at 6, 12 and 18 h. The antigen-associated increase in PKH-26 did not differ significantly between WT and NC at these time points (Fig. 5g). The corresponding increase in MHCII was smaller in NC at 12 h, but not at 6 or 18 h (Fig. 5h). At 12 h, antigen-pulsed WT and NC cultures had similar absolute MHCII signals, while NC cells had a higher unpulsed baseline (Supplementary Fig. 5g). Thus, the smaller ΔMFI reflects reduced antigen responsiveness at this time point, rather than less total MHCII accumulated in pulsed NC cultures.

The presence of C9B7W during coculture did not significantly alter the antigen-associated increases in PKH-26 or MHCII in either genotype (Supplementary Fig. 5h). Preventing cleavage therefore changed receptor regulation without generally enhancing membrane acquisition. We next examined whether altered surface regulation was instead accompanied by a change in how NC Tregs organized their encounters with DCs.

### Noncleavable LAG3 changes the antigen response of Treg–DC contacts

Live three-dimensional imaging captured both sustained and transient OT-II NC iTreg encounters with antigen-pulsed DCs (Fig. 6a,b; Supplementary Videos 9 and 10). Across the measured population, the overlap between reconstructed NC iTreg and DC volumes was lower than for WT contacts, indicating less extensive interface engagement (Fig. 6c).

**Figure 6.**
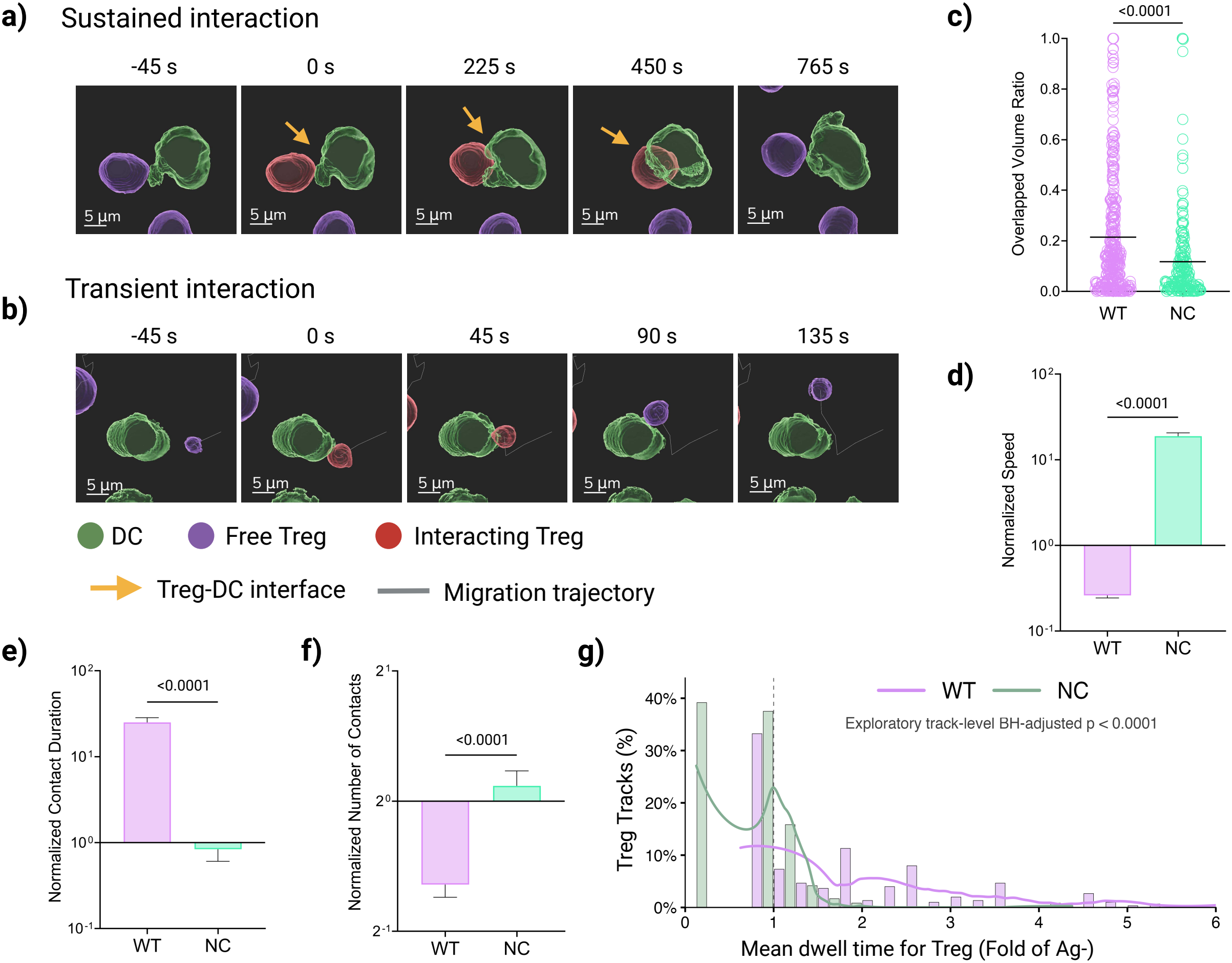
Noncleavable LAG3 alters Treg–DC contact dynamics and interface engagement. OT-II WT and NC iTregs were cocultured with unpulsed or cognate antigen-pulsed DCs and imaged by three-dimensional time-lapse microscopy at 45 s intervals. **(a,b)** Representative NC iTregs exhibiting sustained **(a)** or transient **(b)** interactions with antigen-pulsed DCs. Times are relative to the first interacting frame (0 s); a shows selected frames at −45, 0, 225, 450 and 765 s, and b shows consecutive frames at −45, 0, 45, 90 and 135 s. DCs are green, free Tregs are purple and interacting Tregs are red. Yellow arrows identify Treg–DC interfaces and gray lines indicate migration trajectories. Scale bars, 5 μm. Corresponding recordings are provided in Supplementary Videos 9 and 10. **(c)** Overlapped-volume ratio in antigen-pulsed cultures, averaged for each cell across interacting frames. **(d–f)** Normalized speed **(d)**, contact duration **(e)** and number of contacts **(f)** for antigen-pulsed WT and NC iTregs. Each cell’s value was divided by the mean of its genotype- and imaging-date-matched unpulsed controls. **(g)** Distributions of mean observed contact-episode dwell time per antigen-pulsed Treg, normalized to the corresponding genotype- and imaging-date-matched unpulsed mean. Bars show percentages of Treg tracks and curves show LOESS-smoothed binned percentages; the dashed line marks the unpulsed reference value of 1. The analysis in g includes 301 WT and 120 NC pulsed tracks from two matched imaging dates per genotype. The exploratory two-sided Mann–Whitney U comparison was adjusted across the three genotype pairwise comparisons using the Benjamini–Hochberg procedure (adjusted *P* < 0.0001). Contact duration in e and episode dwell time in g are distinct summaries of the tracked contacts. The horizontal lines in c show means; bars in d–f show mean ± SEM. Experiments were repeated three times. Two-sided unpaired t-tests were used in c–f. *P* values are indicated on the plots.

Normalization to genotype- and date-matched unpulsed controls revealed sharply different antigen responses. WT iTregs slowed and increased contact duration, whereas NC cells had greater normalized speed and little antigen-associated prolongation of contact (Fig. 6d,e). Normalized contact number was also higher for NC than WT (Fig. 6f). Within NC cultures, antigen increased speed and reduced contact duration, while the contact-number comparison was not significant (Supplementary Fig. 6a–c).

The episode-based dwell analysis reinforced this distinction. Antigen-pulsed WT tracks extended further above their unpulsed reference than NC tracks (Fig. 6g), whereas the NC pulsed-versus-unpulsed comparison did not detect a shift (Supplementary Fig. 6d). These findings identify an NC interaction state distinct from both WT and KO. Receptor absence permitted prolonged baseline association with restricted interfaces; resistance to cleavage altered antigen-responsive motility and contact organization while retaining substantial late acquisition of DC material.

### Noncleavable LAG3 attenuates antigen-associated force reinforcement

The NC phenotype raised a final question: is receptor presence sufficient for antigen recognition to reinforce the contact mechanically? NC iTregs showed no significant force difference among unpulsed, antigen-pulsed and antigen-pulsed plus C9B7W conditions (Fig. 7a). Normalized ΔF was greater in antigen-pulsed WT than NC or KO iTregs, while NC and KO did not differ significantly (Fig. 7b). Representative traces and recordings illustrate the NC measurements (Supplementary Fig. 7; Supplementary Videos 11 and 12). Thus, preventing cleavage preserved the receptor but failed to preserve the WT pattern of antigen-associated mechanical reinforcement. Receptor presence and retention of its cytoplasmic sequence therefore did not reproduce WT mechanical reinforcement. Together, the deletion and NC comparisons support a model in which regulated LAG3 availability helps coordinate antigen recognition with the development and resolution of a productive regulatory interface (Fig. 7c). Contact persistence, receptor abundance and late membrane accumulation each capture part of that state, but none alone predicts its organization.

**Figure 7.**
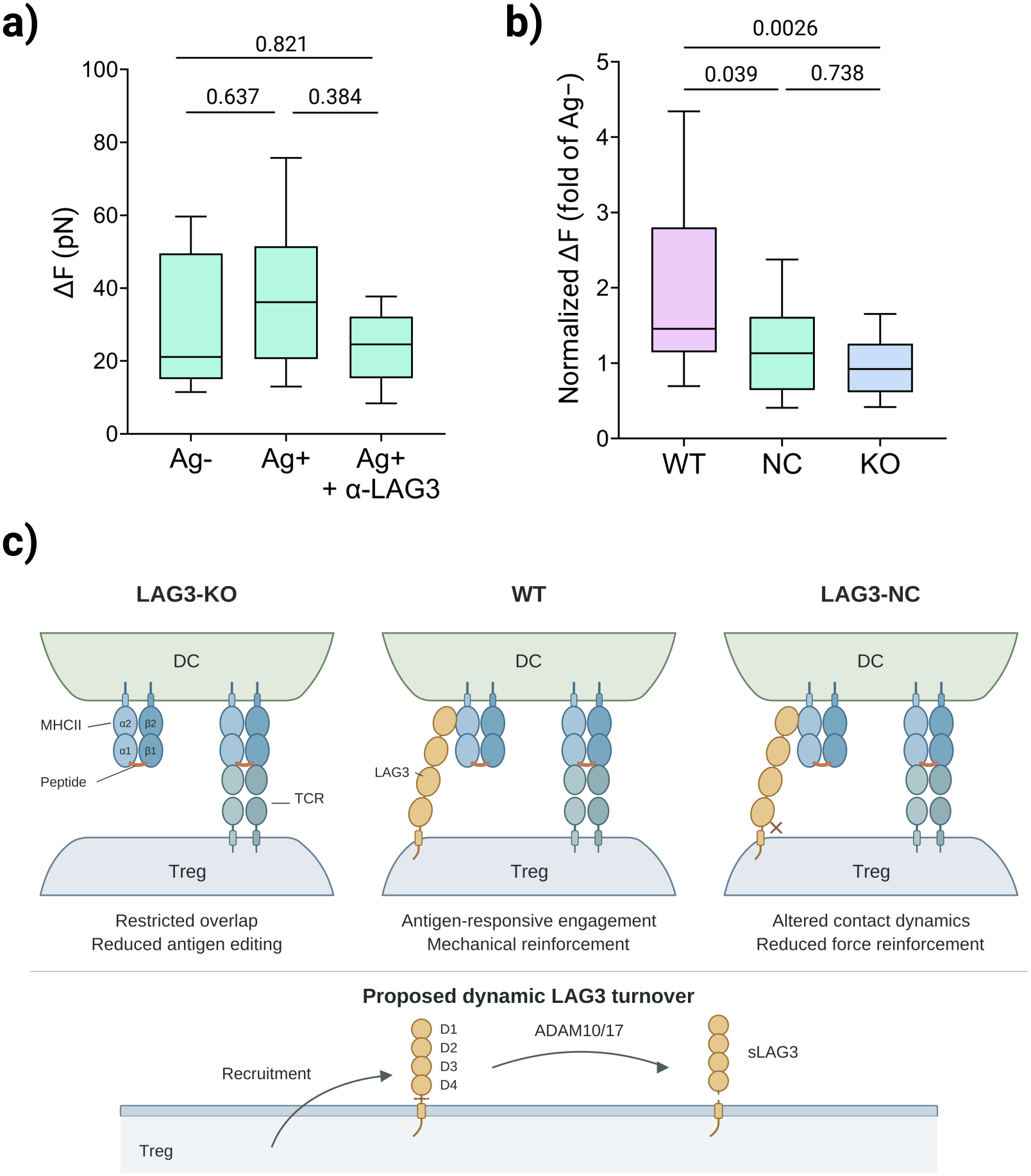
Noncleavable LAG3 attenuates antigen-associated mechanical reinforcement. **(a)** Detachment-associated force increase (ΔF) for NC OT-II iTregs interacting with unpulsed (Ag−) or OVA₃₂₃–₃₃₉-pulsed (Ag+) DCs, with or without C9B7W pretreatment in the antigen-pulsed condition. No significant difference was detected among the displayed comparisons. Optical-trapping experiments were performed in at least two independent experiments. **(b)** Normalized ΔF for antigen-pulsed WT, NC and LAG3-KO iTregs, calculated by dividing each pulsed-condition ΔF by the mean ΔF of its genotype-matched unpulsed group. Statistical comparisons are indicated on the plot. Boxes show the median and interquartile range (25th–75th percentiles); whiskers extend from the 10th to the 90th percentile. All plotted measurements were included in the analysis. **(c)** Proposed model integrating the contact, antigen-acquisition and force measurements. LAG3 deficiency is associated with restricted interface overlap and reduced cognate antigen editing, whereas WT LAG3 supports antigen-responsive engagement and mechanical reinforcement. NC LAG3 changes contact dynamics and reduces the normalized mechanical response. The lower schematic depicts proposed LAG3 recruitment and ADAM10/17-mediated ectodomain shedding as components of dynamic surface turnover. Representative measured force traces are provided in Supplementary Fig. 7, and NC optical-trap recordings are provided in Supplementary Videos 11 and 12. One-way ANOVA with Tukey multiple comparisons was used in a,b; adjusted *P* values are indicated on the plots.

## Discussion

Our findings identify LAG3 as a regulator of the physical interaction through which antigen-specific Tregs edit DCs. Receptor loss reduced membrane acquisition, cognate pMHCII depletion and suppression of responder proliferation while preserving prolonged DC association and substantial costimulatory remodeling. Preventing receptor cleavage produced a different phenotype, altering motility, interface organization and mechanical reinforcement without generally increasing membrane acquisition. These comparisons reveal productive regulatory engagement as a coordinated state: its effectiveness depends on how contact responds to antigen, not simply on how long it persists or how much LAG3 is detected at the surface.

These findings extend our earlier demonstration that antigen-specific Tregs restrict antigen availability by depleting cognate pMHCII.^2^ Studies using ectopic LAG3 expression in Tcon and engineered cell pairs have shown that LAG3 promotes MHCII transfer and formation of a tight intercellular interface.^14,15^ Our results connect endogenous LAG3-dependent antigen editing in Tregs to contact dynamics, interface geometry and mechanical reinforcement. KO Tregs remained associated with DCs yet formed less extensive interfaces and left more cognate antigen behind. The key distinction is therefore between sustained association and an interface that efficiently removes antigen. Regulated LAG3 availability contributes to that distinction, explaining how an immune checkpoint receptor can support a suppressive Treg function.

Piconewton-scale forces can distinguish antigen-dependent T-cell–DC engagement. Optical trapping of primary OT-II CD4⁺ T cells previously detected an increase in separation force from 3.3 to 8.5 pN after 30 s of contact with antigen-bearing DCs.^25^ Atomic force microscopy also established nanonewton-scale, LFA-1-dependent Treg–DC adhesion, emphasizing the contribution of accessory adhesion molecules and the influence of assay configuration on absolute force.^26^ Our measurements used a shorter contact interval (approximately 12 s) and compared OT-II iTregs with activated Tcon generated from precursors of the same TCR specificity. Under these matched experimental conditions, antigen-associated mechanical reinforcement was evident in WT iTregs but was not detected in activated Tcon (Fig. 4b,c). Differences in assay configuration and activation state should be considered when comparing these measurements with previously reported forces. In a separate 5CC7 experiment, WT iTregs acquired and depleted more cognate pMHCII than activated Tcon (Supplementary Fig. 4b), linking the lineage-specific contact phenotype to differences in antigen editing. Alongside the force sensitivity of TCR recognition,^18,19^ these findings suggest that Treg cell state couples cognate recognition to a distinct adhesive interface. We propose that LAG3 cooperates with accessory adhesion machinery to provide the collective cellular avidity supporting productive membrane engagement. The measured resistance to separation reflects this cellular interface, rather than the force of an individual LAG3 bond.

The functional results distinguish cognate antigen editing from other changes in DC surface ligands. CTLA-4-mediated removal of CD80 and CD86 is an established Treg mechanism.^1,27^ Here, less CD80 and CD86 was detected on KO iTregs, yet both WT and KO iTregs reduced the surface abundance of these ligands on DCs. Treg-associated ligand and residual DC ligand are distinct endpoints: a lower signal on Tregs does not necessarily indicate less depletion from DCs. Despite similar residual DC CD80 and lower residual CD86, KO cocultures retained more cognate pMHCII and supported greater responder proliferation. One possibility is that the remaining pMHCII sustains cognate TCR stimulation (signal 1) despite reduced costimulation (signal 2). The preservation of costimulatory ligand depletion, together with comparable Foxp3 induction and proliferation and prolonged DC contact, argues against a generalized loss of iTreg function. Instead, the findings identify impaired cognate antigen editing as a distinct feature of LAG3 deficiency. This interpretation is consistent with our earlier demonstration that Tregs restrict subsequent cognate DC stimulation by depleting pMHCII.^2^

The physiological consequences of LAG3 loss depend on the cellular and disease context. Germline *Lag3* deficiency does not cause overt spontaneous autoimmunity in nonautoimmune-prone strains, but accelerates diabetes in NOD mice and cooperates with PD-1 deficiency to produce severe autoimmunity.^28^ Such models integrate effects on regulatory and effector compartments. In Treg-restricted models, loss of surface LAG3 through deletion of exon 7 (with soluble LAG3 still produced) enhanced Treg expansion and protection from diabetes in NOD mice, whereas deletion of exons 1–3 impaired control of experimental autoimmune encephalomyelitis and delayed B16 melanoma growth without overt systemic inflammation at baseline.^6,7^ These studies distinguish the effects of LAG3 on Treg expansion and persistence from its contribution to suppressive function, and our work identifies cognate antigen editing as an additional component of Treg activity. The contribution of this mechanism in vivo is likely to depend in part on the fraction of Tregs expressing LAG3. For example, LAG3 is enriched among Tregs retained within tumors rather than uniformly expressed on newly recruited Tregs.^29^ Our differentiation conditions, in contrast, induced LAG3 broadly across the iTreg population (Fig. 5b and Supplementary Fig. 5b,c), enabling us to examine the contribution of this receptor to antigen-specific Treg function.

The NC comparison makes receptor regulation central to this interpretation. ADAM10/17-mediated shedding controls LAG3 availability,^20,21^ yet greater surface expression after NC iTreg differentiation did not preserve WT contact organization or antigen-associated force reinforcement, nor did it generally enhance membrane acquisition. The smaller 12-h antigen-associated increase in MHCII occurred against an elevated unpulsed baseline, emphasizing the distinction between responsiveness to antigen and the amount of material accumulated at a late endpoint. Dynamic turnover may allow LAG3 to be recruited, reorganized and released as an interface develops and resolves (Fig. 7c). The genetic perturbation of cleavage supports a role for regulated LAG3 surface availability in this process.

The altered engagement of NC iTregs also raises the question of how receptor retention influences LAG3-associated intracellular signaling. LAG3 contains a membrane-proximal FxxL motif, the KIEELE sequence and carboxy-terminal glutamate–proline (EP) repeats. The EP-rich region can disrupt co-receptor–Lck association, while proximity to TCR–CD3 contributes to inhibition.^12,13^ In Tregs, mutation of the cytoplasmic domain encoded by exon 8 increases Myc-dependent metabolic programming and impairs suppressive function, linking this intracellular region to metabolic restraint and suppression.^7^ Ligand-induced ubiquitination can further regulate the accessibility of LAG3 signaling motifs.^30^ The NC allele retains these sequences, but altered receptor residence and organization could change how they operate at the Treg–DC interface. Acute C9B7W treatment did not reproduce the effects of receptor deletion under the conditions tested. Although the antibody can disrupt LAG3 dimerization and co-assembly with TCR–CD3,^22,24^ we detected no significant change in interaction force in antibody-treated iTregs or in antigen-associated PKH-26 and MHCII acquisition in C9B7W-containing cocultures. These findings suggest that C9B7W does not reproduce the disruption of productive Treg–DC engagement caused by LAG3 deficiency. The distinct proximal signaling profiles of freshly isolated splenic Tregs and naïve Tcon (Supplementary Fig. 4c,d) provide context for the different ways in which these lineages respond to TCR engagement. Treg suppression can persist after acute inhibition of ZAP70 catalytic activity, whereas conventional T-cell activation depends on that activity.^31^ Such lineage-specific signaling requirements may help explain why LAG3 deficiency has opposite effects on early membrane acquisition by iTregs and activated Tcon.

The dependence of antigen editing on regulated LAG3 availability is particularly relevant to therapeutic approaches that engage inhibitory receptors to control autoimmunity. A membrane-proximal PD-1 antibody can exclude CD45 and suppress experimental inflammatory disease, while the LAG3 agonist IMP761 inhibits antigen-induced T-cell responses.^32,33^ However, enhanced inhibitory-receptor engagement need not uniformly improve Treg function: LAG3 supports metabolic restraint in Tregs but limits their expansion in autoimmune diabetes.^6,7^ The altered behavior of cleavage-resistant Tregs raises the hypothesis that sustained ligation or disturbed receptor turnover could compromise regulatory APC editing even while inhibiting pathogenic effectors. Antibody agonism and genetic cleavage resistance remain distinct perturbations, making the balance between these cellular effects a question of therapeutic mechanism.

In cancer, our findings suggest that LAG3 targeting could influence the antigen available to antitumor CD4⁺ T cells as well as the responsiveness of the T cells themselves. If tumor-antigen-specific Tregs use LAG3 to remove cognate pMHCII from DCs, disrupting this activity could preserve antigen presentation and complement effector-cell checkpoint release. This provides a rationale for evaluating selective depletion of LAG3-expressing suppressive Tregs: removal of the editing cell could prevent continued antigen loss. Fc-dependent intratumoral Treg depletion by anti-CTLA-4 and clinical depletion of LAG3-positive cells by an ADCC-enhanced antibody in psoriasis provide mechanistic precedents.^34,35^ Defined terminally exhausted CD8⁺ states can also acquire suppressor activity,^36^ although LAG3-positive tumor-reactive cells can contribute to the response to combined LAG3–PD-1 targeting.^37,38^ The therapeutic objective would be to restore cognate antigen access while preserving the effector cells able to respond.

Receptor processing offers another way to influence this balance. The tetravalent LAG3–PD-L1 antibody FS118 promotes ADAM10- and ADAM17-dependent LAG3 shedding.^39^ Our findings make dynamic receptor turnover a relevant feature of therapeutic mechanism: an antibody that changes LAG3 residence at the surface may alter Treg–DC engagement even when its effect cannot be described by receptor blockade alone. Evaluating antigen editing alongside effector-cell inhibition could therefore distinguish interventions that appear similar when judged only by LAG3 expression.

LAG3 thus connects an immune checkpoint pathway to the organization of a regulatory cell interface. Its absence shows that prolonged contact can fail to achieve efficient antigen editing; its resistance to cleavage shows that retaining the receptor does not guarantee productive engagement.

This distinction shifts attention toward the timing, location and cellular context of LAG3 activity as determinants of regulatory function and as considerations for therapeutic design.

## Online Methods

### Mice and cell preparation

Antigen-specific CD4^+^ T cells were obtained from 5CC7 or OT-II TCR-transgenic mice on *Rag2*-deficient or *Rag2*-sufficient backgrounds. Constitutive *Lag3*-knockout mice (B6.129S2-*Lag3*ᵗᵐ¹ᴰᵒⁱ/J; The Jackson Laboratory, stock no. 026644; RRID:IMSR_JAX:026644) were crossed with the 5CC7 and OT-II lines; WT and heterozygous mice were used as indicated. Conditional noncleavable *Lag3* mice (*Lag3^NC.L/L^*), provided by Dario Vignali, were crossed with constitutive Foxp3-YFP-Cre mice (B6.129(Cg)-*Foxp3^tm^*^4^*^(YFP/icre)Ayr^*/J; The Jackson Laboratory, stock no. 016959; RRID:IMSR_JAX:016959), and offspring were genotyped. ^21^ OT-II mice crossed with Foxp3-GFP reporter mice (B6.Cg-Foxp3tm1Kuch/J; The Jackson Laboratory, stock no. 035864; RRID:IMSR_JAX:035864) were also used. Male and female mice were 7–9 weeks old. The 5CC7 membrane-acquisition experiments in Fig. 1 used splenic CD11c^+^ DCs from B10.A × C57BL/6 F1 mice; OT-II optical-trap experiments used C57BL/6 DCs. Mice were housed in animal facilities at The Ohio State University (University Laboratory Animal Resources). Animal procedures followed the NIH Guide for the Care and Use of Laboratory Animals and institutional animal-care requirements under the approved IACUC protocol 2022A00000061.

Complete RPMI medium (R10) contained RPMI 1640, 10% heat-inactivated fetal bovine serum, 1 mM sodium pyruvate, 2 mM L-glutamine, 0.1 mM nonessential amino acids, 50 μM 2-mercaptoethanol, 10 mM HEPES and antibiotics. MACS buffer contained PBS, 0.5% BSA and 2 mM EDTA. Splenic naïve CD4⁺ T cells were isolated after mechanical dissociation through a 70-μm strainer and ACK erythrocyte lysis for 2.5 min, using magnetic negative selection with CD44 depletion (Naive CD4⁺ T Cell Isolation Kit, Miltenyi Biotec, 130-104-453).

Induced Tregs (iTregs) and activated conventional CD4⁺ T cells (Tcon) were generated using an adaptation of our previous protocols.^2,40^ Twenty-four-well plates were coated with anti-CD3ε (145-2C11) and anti-CD28 (37.51; both BioLegend), each at 3 μg/mL in PBS, for 2–3 h at 37°C. Naïve cells were seeded at 1 × 10⁶ cells in 1 mL R10 per well with IL-2 (200 IU/mL; TECIN, NCI) and cultured at 37°C. iTreg cultures additionally received CHO-cell-derived TGF-β (15 ng/mL; PeproTech); activated Tcon cultures received no added TGF-β. On day 3, 1 mL R10 containing 200 IU/mL IL-2 was added without removing the existing medium. Cells were harvested on day 4. Viable CD4⁺ Foxp3-GFP⁺ or Foxp3-YFP⁺ iTregs and viable CD4⁺ activated Tcon were purified by fluorescence-activated cell sorting.

### DC isolation and antigen loading

Splenic DC isolation followed the previously described approach with the following conditions.^2^ Spleens were flushed with 2.5 mL R10 containing Liberase (Roche/Sigma-Aldrich, 05401127001) and DNase I (Roche/Sigma-Aldrich, 10104159001), each at 0.28 mg/mL, minced and incubated for 30 min at 37°C with gentle inversion every 5 min. Suspensions were filtered through a 70-μm strainer, centrifuged at 500 × g for 5 min, treated with ACK for 2.5 min and washed. Cells were incubated in 400 μL MACS buffer with 100 μL CD11c MicroBeads (Miltenyi Biotec, 130-125-835) per spleen for 15 min at 4°C. After washing, cells were resuspended in 500 μL MACS buffer per spleen, filtered and positively selected using the Posseld2 program on an autoMACS Pro separator (Miltenyi Biotec).

For OVA-dependent assays, DCs were pulsed with OVA₃₂₃–₃₃₉ at 2–5 μM for 1 h at 37°C, washed and resuspended in R10. Unpulsed controls underwent the same handling without peptide. For 5CC7 experiments, DCs were loaded with MCC₈₈–₁₀₃ for 1 h (3 μM in Fig. 1) and washed before coculture.

### Membrane acquisition, surface phenotyping and suppression

DC membranes were labeled with PKH-26 (Sigma-Aldrich, PKH26GL; 4 μM), and DCs and T cells were cocultured at a 1:1 ratio for membrane-transfer measurements using the established approach.^2,41^ At the indicated coculture endpoints, conjugates were dissociated in MACS buffer containing 2 mM EDTA. T-cell-associated PKH-26 and total MHCII fluorescence were quantified by flow cytometry. The D4 antibody detected cognate MCC₈₈–₁₀₃–I-Eᵏ complexes on 5CC7 T cells and residual complexes on DCs; total MHCII, CD80 and CD86 were measured separately. D4 was conjugated to Alexa Fluor 647 for the measurements in Fig. 3. WT–NC time courses were sampled at 6, 12 and 18 h. Antigen-associated fluorescence was calculated as ΔMFI = MFI(Ag+) − MFI(Ag−) within each genotype, treatment and time point. MFI denotes mean fluorescence intensity.

Surface LAG3 was measured on naïve cells, differentiated iTregs and activated Tcon, and after DC coculture as indicated. For the membrane-acquisition time course in Supplementary Fig. 5h, WT and NC iTregs were cocultured with DCs in the presence or absence of anti-LAG3 monoclonal antibody C9B7W. Surface LAG3 was detected with fluorochrome-conjugated C9B7W. Cells were stained for 30 min at 4°C, protected from light, and acquired on BD LSRFortessa or BD LSR II cytometers; data were analyzed in FlowJo 10.8.1. Antibodies, fluorochromes and immunoblot reagents are listed in Supplementary Table 1.

Antigen-specific suppression was assessed by culturing 1 × 10⁵ e450 (Thermo Fisher Scientific, 65-0842-85)-labeled naïve 5CC7 responder CD4⁺ T cells with 10⁴ DCs loaded with 2 µM MCC and e670 (Thermo Fisher Scientific, 65-0840-85)-labeled WT or KO 5CC7 iTregs in 200 μL in flat-bottom 96-well plates (Corning). Treg:responder ratios were 1:32, 1:16, 1:8, 1:4 and 1:2. Responder proliferation was measured after 72 h as the percentage of cells within the divided-cell gate. The separate iTreg proliferation control used e670-labeled iTregs cultured with MCC-pulsed DCs for 4 days.

### Live-cell microscopy

For the 5CC7 membrane-acquisition recordings (Fig. 1; Supplementary Videos 1 and 2), 35-mm dishes with 14-mm glass-bottom wells (MatTek) were coated with fibronectin (10 μg/mL) for 1 h at room temperature and washed twice. DCs were seeded, pulsed with 3 μM MCC and washed before T-cell addition. Tregs were labeled with e450 and surface CD4–AF488 (clone RM4-5); DCs were labeled with PKH-26 and e670. Three-dimensional time-lapse images were acquired with a Leica SP8 inverted confocal microscope and 63× objective at 45 s intervals.

For spinning-disk imaging (Figs. 2 and 6; Supplementary Videos 3, 4, 9 and 10), eight-well glass-bottom chambers (ibidi, cat. no. 80827) were coated with fibronectin (50 μg/mL) for 20 min at 37°C and washed three times with PBS. DCs (2 × 10⁵ in 150 μL) adhered for 30 min before addition of 2 × 10⁵ T cells in 150 μL R10 and a 10-min settling period. DC membranes were labeled with PKH-26 and Tregs with e450. Imaging was performed using a Nikon Eclipse Ti-E microscope equipped with a Yokogawa CSU-W1 spinning-disk system, a Nikon CFI Plan-Apo Lambda 100× oil-immersion objective (NA 1.45), 405- and 561-nm excitation and a Photometrics Prime 95B sCMOS camera. Exposure was 50 ms. Ten z-planes were acquired every 45 s for 4 h at 37°C, 5% CO₂, with voxel dimensions of 0.11 × 0.11 × 1.00 μm.

### Image segmentation, tracking and interaction analysis

Surface reconstruction followed an adaptation of our microscopy-analysis workflow using Imaris 11.1.0 (Oxford Instruments).^42^ Briefly, DC and iTreg surfaces were generated from their respective fluorescence channels using Machine Learning Segmentation with 0.220-μm Surface Detail smoothing. Foreground and background annotations at multiple time points trained the classifier; predictions were visually inspected and refined. Touching cells were separated using Split Touching Objects, with a seed-point diameter below the smallest measured cell diameter. Surfaces were tracked with the Brownian Motion algorithm; maximum linking distances were selected from observed frame-to-frame displacement. Tracks were filtered by track duration and visually inspected for completeness and connectedness.

Object–Object Statistics classified an iTreg as interacting when its shortest distance to a DC surface was negative. Consecutive interacting frames constituted one observed contact episode. Track speed, contact number and contact-class duration were obtained from the Imaris outputs “Track Speed,” “Track Number of Contacts,” and “Track Class Duration Class,” respectively. Mean observed episode dwell time was calculated per tracked iTreg using the 45 s sampling interval and analyzed separately from the contact-class duration statistic. Segmented overlap was measured using Overlapped Volume Ratio, with overlapping volume expressed relative to the three-dimensional volume of the individual iTreg. Frame-level overlap values were grouped by track within each recording and averaged across interacting frames to obtain one value per cell.

CSV exports were processed in R using RStudio 2025.05.1+513 and in GraphPad Prism 11. For normalized analyses, each antigen-pulsed cell’s value was divided by the mean of the corresponding metric in genotype-matched, same-date unpulsed controls. This procedure was applied to normalized speed, contact-class duration, contact number and episode dwell time, as indicated in the figures. Representative interaction sequences are shown in Fig. 2d and Fig. 6a,b; overlap is quantified in Fig. 2e and Fig. 6c.

### Optical tweezers measurements and force analysis

OT-II T-cell–DC separation forces were measured using a C-Trap optical tweezers system (LUMICKS). Coverslips (24 × 30 mm, No. 1.5; Fisher Scientific, 12541029) were coated with fibronectin (50 μg/mL) for 20 min at 37°C and washed three times. Approximately 3.5 × 10⁵ DCs adhered for 20 min at 37°C and 5% CO₂, followed by two rinses. Coverslips were mounted with the DC surface facing a glass slide, using double-sided tape as channel spacers. T cells (50 μL at 2 × 10⁶/mL) were introduced in L-15 medium containing 5% heat-inactivated FBS, and chambers were sealed and transferred to the instrument, prewarmed to 37°C for 1 h. Measurements were acquired over approximately 1–1.5 h after sealing. For antibody-treated measurements, cells were preincubated with C9B7W (10 μg/mL) for 30 min at 37°C, and antibody remained present during measurement.

Individual T cells were captured in trap 1, configured at 100%, with overall laser power at 50% and trap power at 20%. The nanostage was positioned approximately 5–7 μm away from the coverslip, adjusted for cell size. T cells approached the DC along the x-axis at 3 μm/s until approximately 15 pN was detected, remained in contact for approximately 12 s and were retracted at 1 μm/s. Force and trap position were recorded over time. Supplementary Videos 5–8 illustrate WT and KO encounters in Fig. 4; Supplementary Videos 11 and 12 illustrate NC encounters in Fig. 7. Optical trap stiffness was calibrated using the thermal noise power spectrum method implemented in LUMICKS BlueLake software. Calibration was performed at 37°C using the diameter of the trapped cell measured from bright-field images. Force data were acquired at approximately 78.12 kHz.

Custom Python scripts incorporating LUMICKS Pylake extracted force and position data and downsampled them by a factor of 1,000. Retraction was identified from trap velocity using a target of 1 μm/s; the preceding contact interval had a velocity below 0.10 μm/s. Force traces were smoothed with a five-point moving average. SciPy identified the first prominent peak within 5 s of retraction onset, initially requiring prominence ≥15 pN, height ≥10 pN and a difference ≥10 pN from the force at retraction onset. If these criteria did not identify a peak, additional extrema and slope changes were evaluated, followed where necessary by visual selection. Measurements were excluded when no interaction was detected, the T cell remained attached after retraction, the DC detached, the T cell appeared nonviable or blebbed, or the force peak fell outside the 5-s window. The detachment-associated force increase was ΔF = |*F*_peak_ − *F*_load_|, where *F*_load_ was the force at retraction onset. Traces were visually inspected, and peak force, ΔF and peak time were compiled. For Fig. 7b, each pulsed-condition ΔF value was divided by the mean ΔF of its genotype-matched unpulsed group.

### Signaling measurements

For signaling analyses, CD4⁺Foxp3-GFP⁺ regulatory T cells (Tregs) and CD4⁺CD44^lo^CD62L^hi^Foxp3-GFP⁻ naïve Tcon were freshly purified by flow cytometric sorting from naïve Foxp3-GFP reporter mice. Both populations were stimulated with anti-CD3/CD28-coated Dynabeads at a bead-to-cell ratio of 3:1, with unstimulated cells included as controls.

For phosphoflow, samples were processed using previously described fixation and permeabilization procedures.^43,44^ Cells were fixed with Fix Buffer I (BD Biosciences) for 10–15 min at 37°C and permeabilized with prechilled Perm Buffer III (BD Biosciences) for 30 min on ice. After washing to remove the methanol-containing permeabilization buffer, cells were stained with AF647-conjugated anti-p-Lck (Tyr394), PerCP-Cy5.5-conjugated anti-p-ZAP70 and PE-conjugated anti-p-Akt antibodies for 30 min at 4°C, washed and analyzed by flow cytometry.

Phosphorylation was assessed in freshly isolated WT Tregs and naïve Tcon under unstimulated conditions and at the indicated times after stimulation (Supplementary Fig. 4c).

Immunoblotting assessed phosphorylated ZAP70 (Y319) (clone 65E4, cat. 2717), total ZAP70 (clone D1C10E, cat. 3165), phosphorylated Lck (Y394) (cat. PA5-104755), total Lck (cat. 2752), phosphorylated S6 (Ser235/236) (clone D57.2.2E, cat. 4858), total S6 (clone 5G10, cat. 2217), total mTOR (cat. 2972) and β-actin (cat. 4967) in unstimulated and stimulated Tregs and naïve Tcon at the indicated times (Supplementary Fig. 4d). Separate comparisons of WT and *Lag3*-knockout Tregs assessed phosphorylated STAT5 (Tyr694) (clone 14H2, cat. 9356), total STAT5 (clone D2O6Y, cat. 94205) and β-actin (cat. 4967), with densitometric quantification of STAT5/β-actin and phosphorylated STAT5/total STAT5 ratios (Supplementary Fig. 1b). All antibodies were purchased from Cell Signaling Technology, except the phosphorylated Lck antibody, which was obtained from Thermo Fisher Scientific. Stimulated and unstimulated cells were lysed in RIPA buffer supplemented with protease and phosphatase inhibitor cocktail (Thermo Fisher Scientific, 78440). Protein concentrations were determined by BCA assay (Thermo Fisher Scientific, 23227), and 10 μg of protein per sample was separated by SDS–PAGE. Proteins were wet-transferred onto methanol-activated PVDF membranes overnight at 20 V and 4°C. Membranes were then blocked with 5% BSA for 1.5 h at room temperature and incubated with primary antibodies (1:1000), followed by the appropriate HRP-conjugated secondary antibodies (goat anti-rabbit IgG, CST, 7074; horse anti-mouse IgG, CST, 7076; 1:2000). Signals were detected using enhanced chemiluminescence (ECL) (Western ECL Substrate, Bio-Rad, 1705060S) and imaged using a ChemiDoc MP imaging system (Bio-Rad).

### Statistical analysis

Assays were repeated in three independent experiments unless otherwise specified; culture assays were performed in triplicate where indicated. Optical-trapping experiments were performed in at least two independent experiments. Two-way ANOVA was used with Šidák multiple comparisons in Fig. 1b, Fig. 3b,d,h, Fig. 5e and Supplementary Fig. 1d,e; with Tukey multiple comparisons in Fig. 1d,e and Supplementary Figs. 4b and 5c; and with uncorrected Fisher’s least significant difference comparisons in Fig. 5c. One-way ANOVA was used with Tukey multiple comparisons in Fig. 2a,b, Fig. 4b–d and Fig. 7a,b, and with Šidák multiple comparisons in Fig. 3f,g,i. Two-sided Welch’s t-tests were used in Fig. 2e and Supplementary Fig. 6a–c, two-sided unpaired t-tests in Fig. 6c–f, and a two-sided Mann–Whitney U test in Supplementary Fig. 1b. For contact-episode dwell distributions, exploratory two-sided Mann–Whitney U (Wilcoxon rank-sum) tests were adjusted using the Benjamini–Hochberg procedure across the three genotype comparisons for normalized pulsed values, or across the three within-genotype antigen comparisons for raw dwell times. The normalized dwell analysis used 301 WT, 157 KO and 120 NC pulsed tracks from two matched imaging dates per genotype; corresponding unpulsed baselines comprised 76 WT, 158 KO and 115 NC tracks. Force box plots show the median and interquartile range, with whiskers at the 10th and 90th percentiles; all plotted measurements were included in the analysis. The displayed WT–NC fluorescence time course used three culture tubes per condition, except WT 6-h Ag+ without antibody, which used two. Absolute MFI in this time course is shown as mean ± SEM. WT–NC comparisons of absolute MFI used two-sided Welch’s t-tests with Holm adjustment across the three time points separately for each marker and antigen condition. For ΔMFI, the SEM was propagated as the square root of the sum of the squared SEMs of the pulsed and unpulsed groups. Four-group contrasts were evaluated using Welch–Satterthwaite inference with Holm adjustment across the three time points within each marker/comparison family. Other summaries and error bars are defined in the figure legends. *P* < 0.05 was considered significant; ns denotes *P* ≥ 0.05, and *, **, *** and **** denote *P* < 0.05, *P* < 0.01, *P* < 0.001 and *P* < 0.0001, respectively.

## Acknowledgements

This work was supported by the National Institutes of Health grant DP2AI154451 and research funds from The Ohio State University College of Medicine. We thank Dario Vignali for providing the noncleavable LAG3 mice. V.I.A.-M. and C.K. were supported by NIH grants R01GM127526 and R21NS143024 and the NSF Faculty Early Career Development Program (award no. 1751113). Support for the LUMICKS C-Trap was provided by the National Institutes of Health (S10OD028705 to C.K.). We thank members of the LUMICKS team for their helpful insights and acknowledge the use of NSL facilities and the support of its staff. Partial funding for shared facilities used in this research was provided by the Center for Emergent Materials, an NSF MRSEC (award no. DMR-2011876). We thank The Ohio State University Campus Microscopy and Imaging Facility (CMIF) for access to microscopy resources and Imaris analysis software. Schematics were created with BioRender.com.

## Author contributions

B.A. conceived the project and directed the study. V.S., V.I.A.-M. and T.N. contributed equally to experimental work, data analysis and interpretation. A.C., M.P.M., J.A.S., R.A., I.Y., S.A.M., C.H.Z. and E.M.C. contributed to experiments, sample preparation, data acquisition and analysis. S.M.G. and R.L.P. provided technical assistance with experimental work. O.K. contributed to experiments and data analysis. E.M.S. contributed resources and scientific advice. C.K. conceived the optical-trap assay configuration and supervised the optical-trapping and spinning-disk imaging experiments and analysis. V.I.A.-M. performed the optical-trapping and spinning-disk imaging experiments and analysis. M.A. contributed to experimental design, performed and supervised immunological experiments, and contributed to methodology and interpretation. C.K., M.A. and B.A. jointly supervised the work. B.A. wrote the manuscript with contributions from the other authors.

---

**Supplementary Figure 1.**
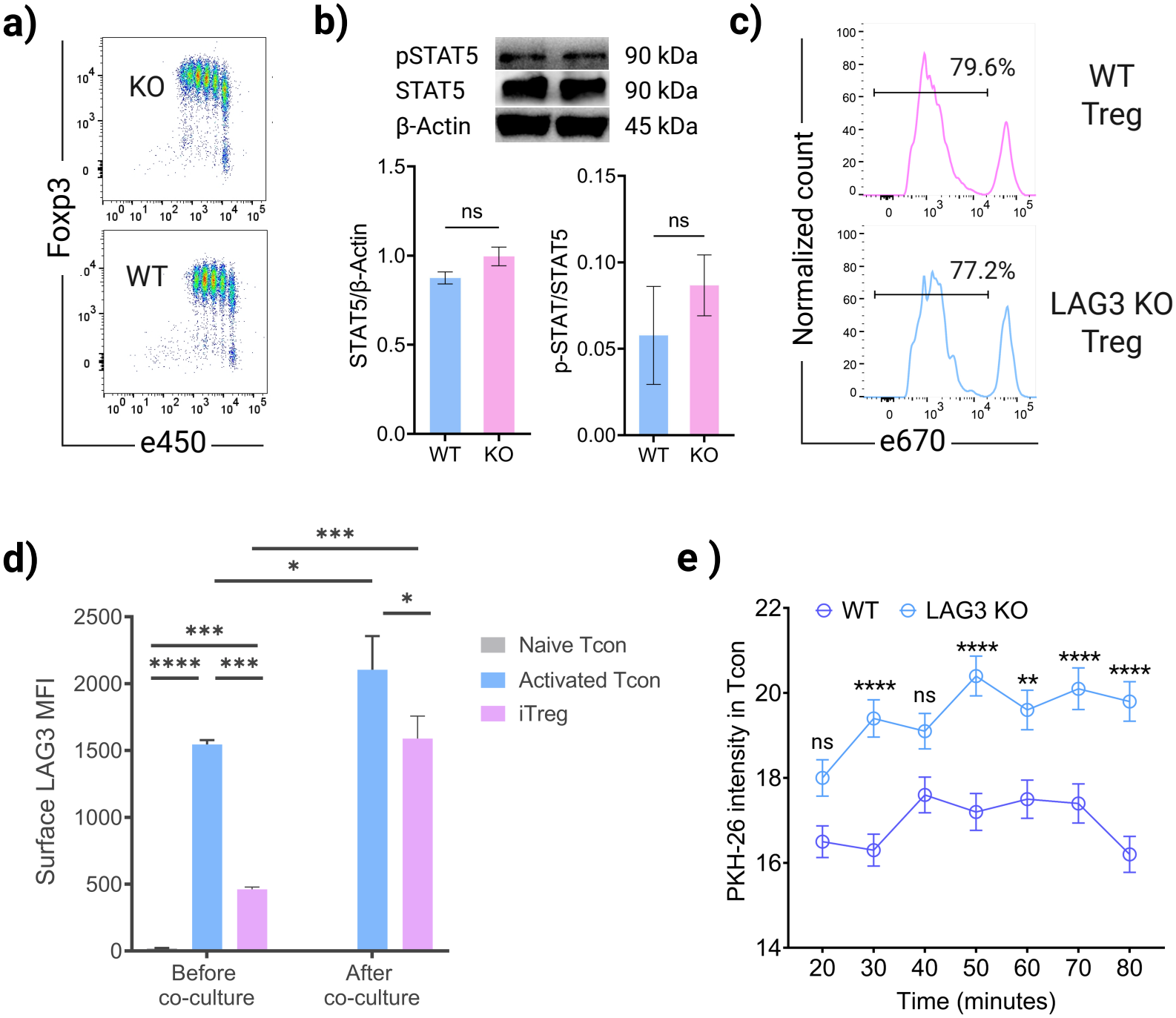
Differentiation, proliferation and membrane acquisition in regulatory and conventional T cells. **(a)** Representative Foxp3-versus-e450 flow cytometry plots on day 4 of WT and LAG3-KO iTreg differentiation; e450 dilution indicates proliferation during differentiation. **(b)** Immunoblots for phosphorylated STAT5, total STAT5 and β-actin, with densitometric STAT5/β-actin and pSTAT5/STAT5 ratios. Bars show mean ± SD. **(c)** Representative e670 dye-dilution histograms of WT and KO 5CC7 iTregs after 4 days of coculture with MCC-pulsed DCs. The indicated gates contain 79.6% of WT and 77.2% of KO iTregs, respectively. **(d)** Surface LAG3 MFI on naïve conventional CD4^+^ T cells, activated conventional T cells and iTregs before and, where indicated, after coculture with DCs. Bars show mean ± SD. **(e)** PKH-26 fluorescence intensity in WT and KO 5CC7 activated conventional T cells during an 80-min imaging sequence acquired within the first 2 h of coculture with MCC-pulsed DCs; points show mean ± SD. Experiments were repeated three times. Mann-Whitney U tests were used in b, and two-way ANOVA with Šidák multiple comparisons was used in d,e. ns, *P* ≥ 0.05; \**P* < 0.05; \*\**P* < 0.01; \*\*\**P* < 0.001; \*\*\*\**P* < 0.0001.

**Supplementary Figure 2.**
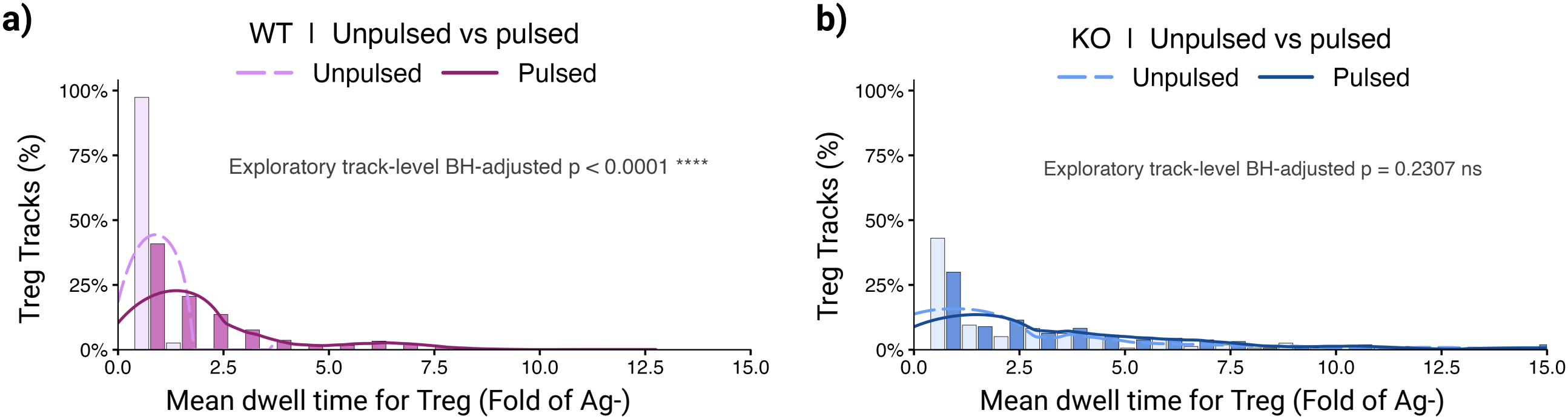
Antigen-associated changes in contact-episode dwell distributions within WT and LAG3-KO iTregs. Distributions of mean observed contact-episode dwell time per Treg in unpulsed and antigen-pulsed cultures are shown for **(a)** WT and **(b)** KO iTregs. For display, each value was normalized to the genotype- and imaging-date-matched unpulsed mean and is expressed as fold of Ag−. Bars show the percentage of Treg tracks per bin; dashed curves denote unpulsed cultures and solid curves denote antigen-pulsed cultures. Curves are LOESS-smoothed binned percentages. Images were acquired at 45 s intervals. Experiments were repeated three times; this analysis used the subset with matched pulsed and unpulsed recordings from two imaging dates per genotype. Track numbers in unpulsed and pulsed cultures, respectively, were WT, *n* = 76 and 301, and KO, *n* = 158 and 157. Exploratory two-sided Mann-Whitney U tests used raw mean dwell times, with Benjamini-Hochberg adjustment across the three within-genotype comparisons (WT, KO and NC). Adjusted *P* < 0.0001 for WT and *P* = 0.2307 for KO. These distributions complement the between-genotype comparison in Fig. 2c. ns, *P* ≥ 0.05; \*\*\*\**P* < 0.0001.

**Supplementary Figure 3.**
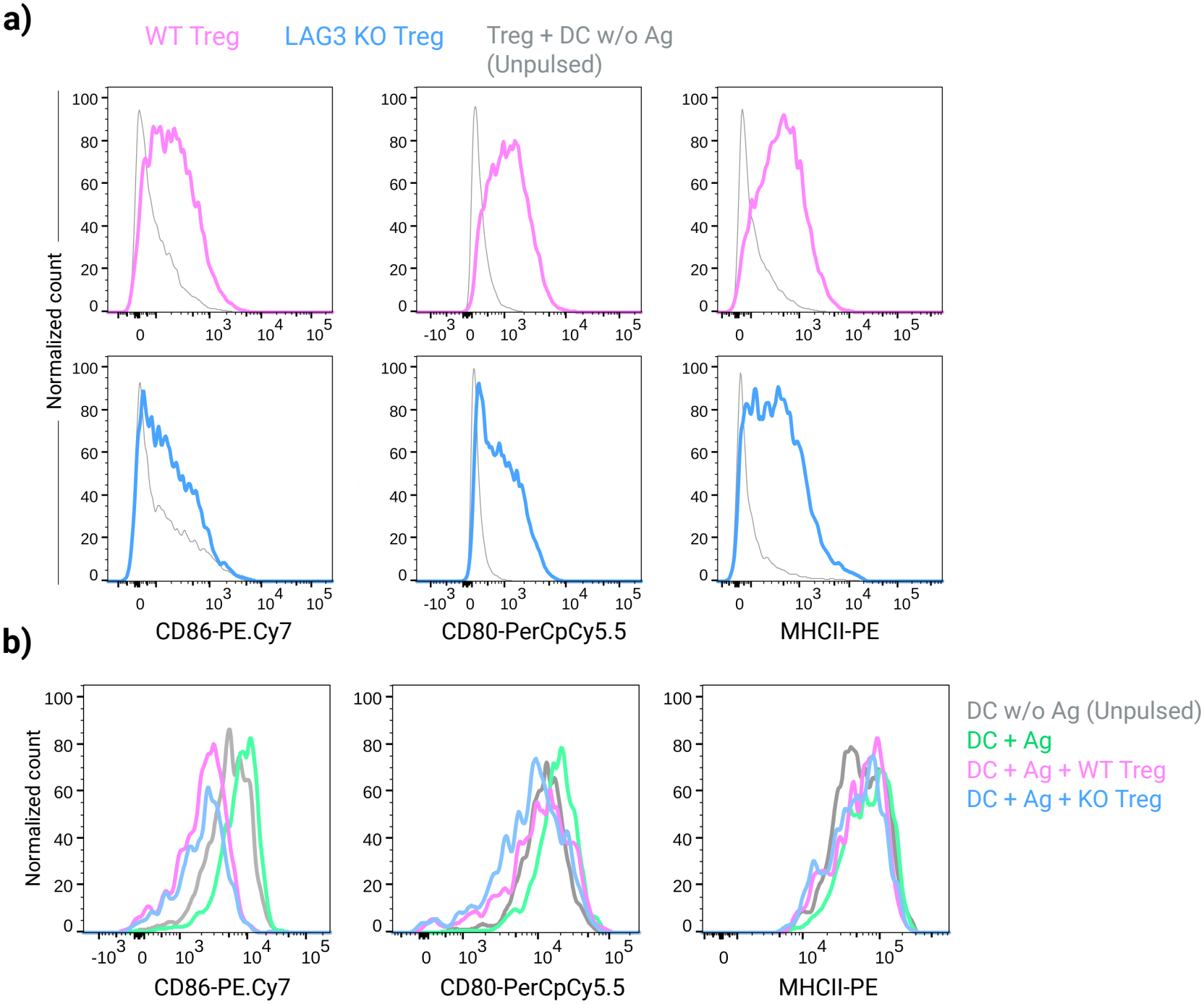
Treg-associated and residual DC surface CD80, CD86 and MHCII after coculture. Representative flow cytometry histograms after 18 h of coculture of WT or LAG3-KO 5CC7 iTregs with unpulsed or MCC_88-103_-pulsed dendritic cells (DCs). **(a)** Surface CD86 (left), CD80 (middle) and total MHCII (right) on WT iTregs (upper row, magenta) and KO iTregs (lower row, blue). Colored traces show antigen-pulsed cocultures, and gray traces show matched unpulsed cocultures. **(b)** Residual surface CD86 (left), CD80 (middle) and total MHCII (right) on DCs cultured without antigen (gray), with antigen alone (green), or with antigen plus WT (magenta) or KO (blue) iTregs. CD86 was detected with PE-Cy7, CD80 with PerCP-Cy5.5 and MHCII with PE. Histograms show normalized cell counts. Quantification of Treg-associated CD80 and CD86 is shown in Fig. 3h, and quantification of residual DC MHCII, CD80 and CD86 is shown in Fig. 3g,i. Experiments were repeated three times.

**Supplementary Figure 4.**
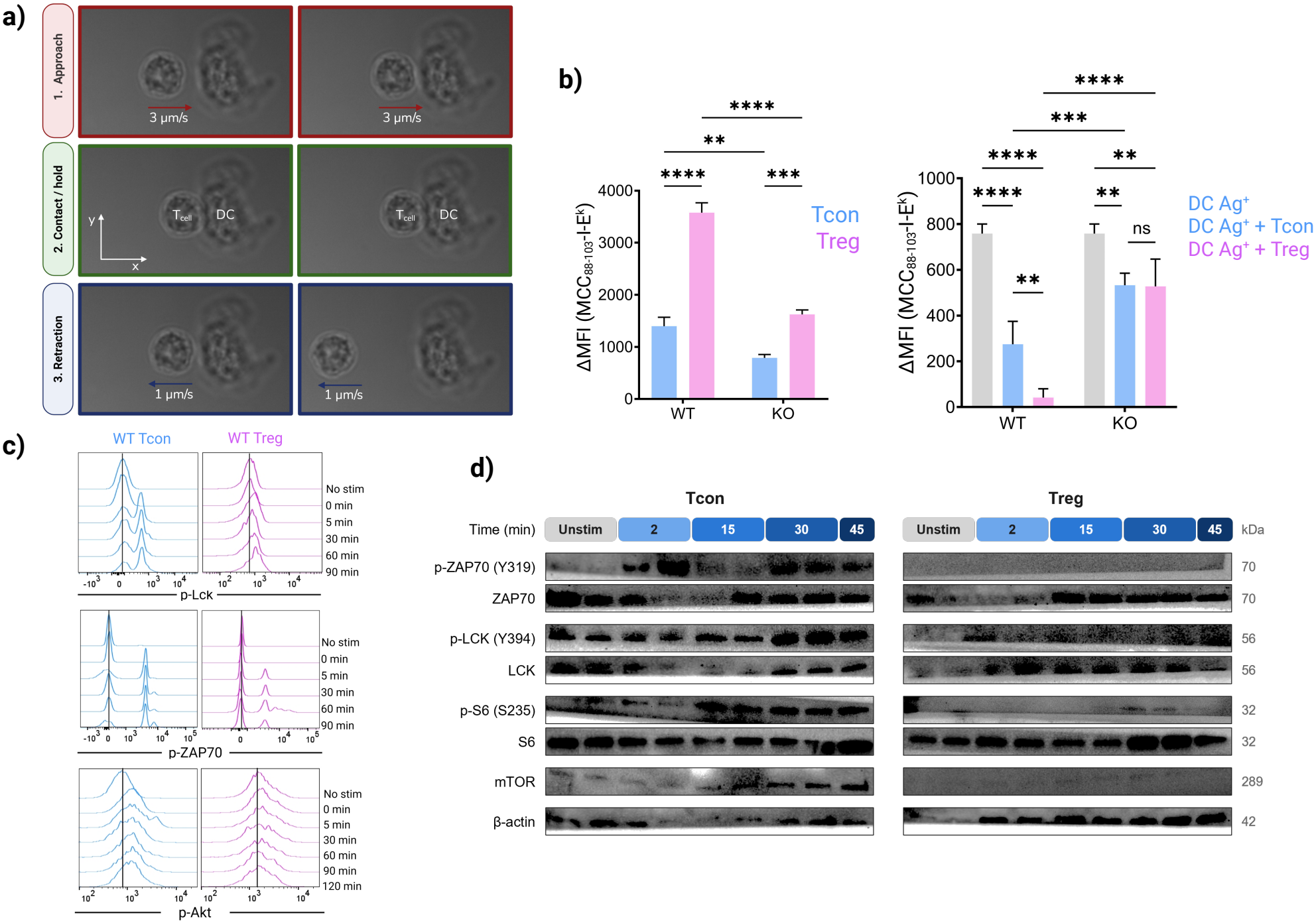
Optical-trap imaging, cognate antigen acquisition and signaling responses in conventional CD4^+^ T cells and Tregs. **(a)** Representative bright-field images of T-cell-DC pairs during approach, contact/hold and retraction in the optical-trap assay. Approach and retraction velocities were 3 and 1 μm/s, respectively. **(b)** Cognate MCC_88-103_-I-E^k^ signal acquired by WT or LAG3-KO activated conventional T cells and iTregs (left), and the corresponding signal remaining on DCs after coculture with these populations (right), detected with D4. ΔMFI was calculated as the antigen-pulsed MFI minus the matched unpulsed MFI. Gray bars denote DC controls. This experiment is distinct from that shown in Fig. 3. Bars show mean ± SD. **(c)** Representative phosphoflow profiles of freshly flow-sorted splenic WT naïve conventional CD4^+^ T cells and Foxp3-GFP^+^ Tregs for p-Lck, p-ZAP70 and p-Akt under unstimulated conditions and after anti-CD3/CD28 bead stimulation (bead:cell ratio, 3:1). p-Lck (Y394), p-ZAP70 and p-Akt were detected with AF647-, PerCP-Cy5.5- and PE-conjugated antibodies, respectively. p-Lck and p-ZAP70 are shown at 0, 5, 30, 60 and 90 min; p-Akt additionally includes 120 min. **(d)** Immunoblots of the same freshly isolated cell populations after anti-CD3/CD28 bead stimulation for p-ZAP70 (Y319), total ZAP70, p-Lck (Y394), total Lck, p-S6 (S235/236), total S6, total mTOR and β-actin under unstimulated conditions and at the indicated times. Molecular masses are shown in kDa. Experiments in b-d were repeated three times; optical-trapping experiments were performed in at least two independent experiments. Two-way ANOVA with Tukey multiple comparisons was used in b. ns, *P* ≥ 0.05; \*\**P* < 0.01; \*\*\**P* < 0.001; \*\*\*\**P* < 0.0001.

**Supplementary Figure 5.**
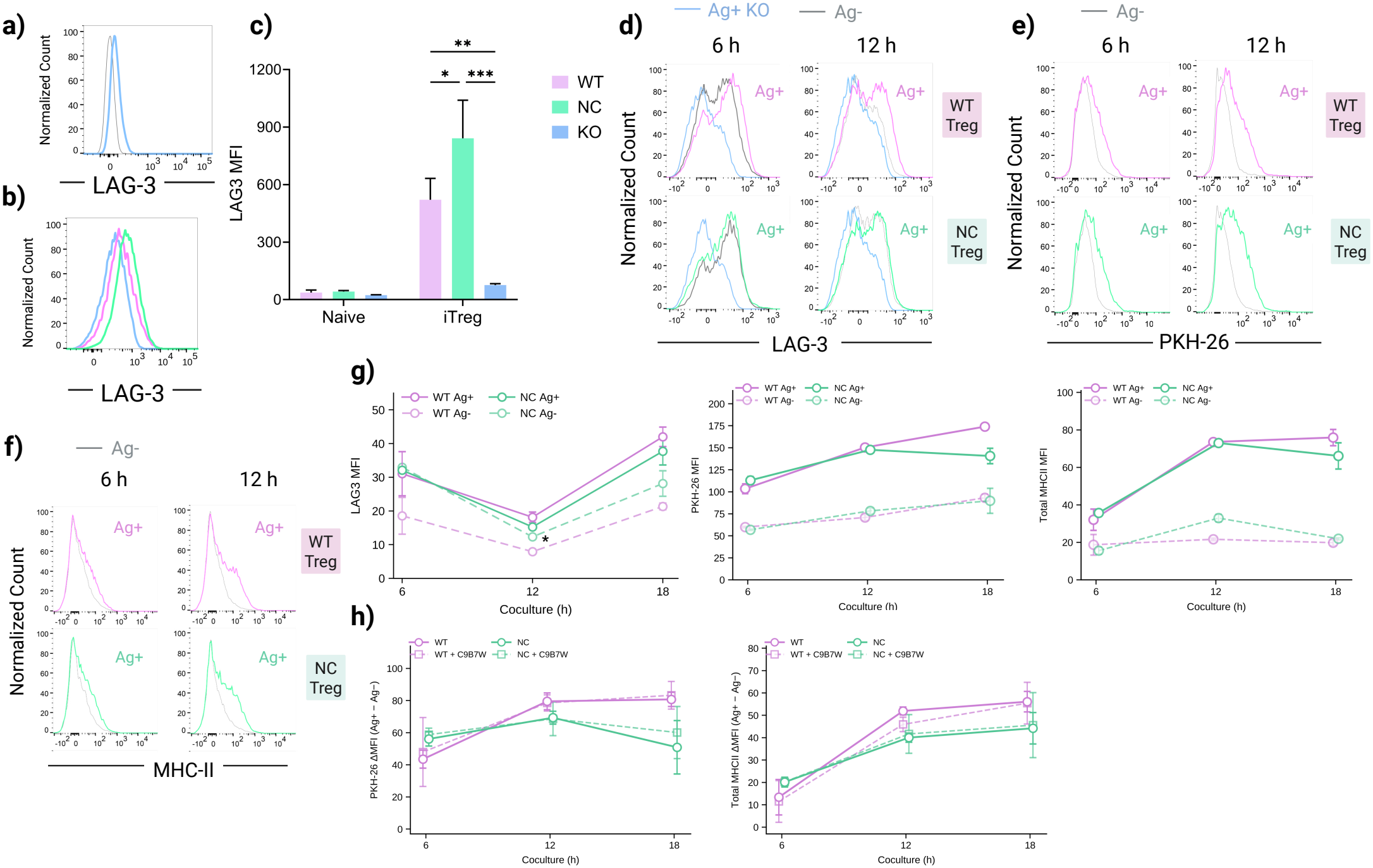
Surface LAG3 controls and time courses of membrane and MHCII acquisition by OT-II WT and NC iTregs. **(a)** Surface LAG3 staining in KO iTregs. **(b)** Overlaid LAG3 histograms for WT, NC and KO cells. **(c)** LAG3 MFI on naïve CD4^+^ T cells and differentiated iTregs of each genotype. Bars show mean ± SD. Two-way ANOVA with Tukey multiple comparisons was used, comparing genotypes separately within the naïve and iTreg groups (three comparisons per family). **(d–f)** Representative LAG3 (d), PKH-26 (e) and total MHCII (f) histograms for WT and NC iTregs after 6 or 12 h with unpulsed (Ag−) or antigen-pulsed (Ag+) DCs. Gray traces indicate unpulsed controls; d also includes antigen-exposed KO controls. **(g)** Absolute LAG3, PKH-26 and total MHCII MFI at 6, 12 and 18 h for WT and NC iTregs under pulsed and unpulsed conditions. Points show mean ± SEM. WT and NC were compared using two-sided Welch t-tests within each antigen condition, with Holm adjustment across the three time points separately for each marker and antigen condition. The asterisk marks the 12-h unpulsed LAG3 comparison (adjusted *P* = 0.0128). **(h)** Antigen-associated increases in PKH-26 (left) and total MHCII (right) MFI for WT and NC iTregs in the presence or absence of C9B7W during coculture. ΔMFI was calculated as the antigen-pulsed mean minus the genotype-, time- and treatment-matched unpulsed mean. Error bars show propagated SEM from the pulsed and unpulsed groups. Antibody effects on ΔMFI were assessed using two-sided four-group Welch–Satterthwaite contrasts with Holm correction across the three time points within each marker/genotype family. Experiments were repeated three times. The displayed time course used three culture tubes per condition, except WT 6-h Ag+ without antibody, which used two. Statistical comparisons are indicated on the plots. \**P* < 0.05; \*\**P* < 0.01; \*\*\**P* < 0.001.

**Supplementary Figure 6.**
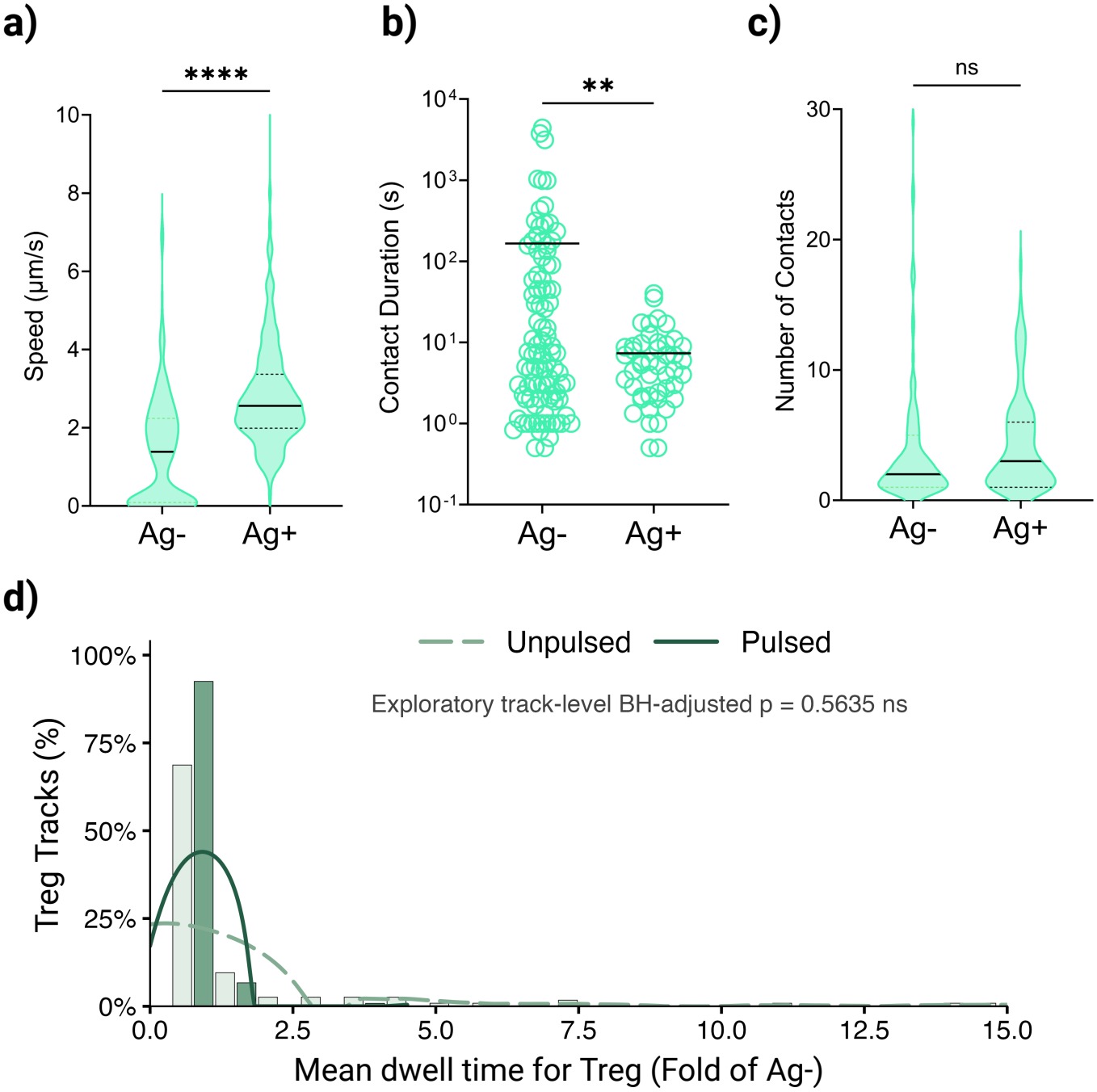
Antigen-associated changes in NC iTreg motility and contact behavior. NC iTregs were cocultured with unpulsed (Ag−) or cognate antigen-pulsed (Ag+) DCs and imaged at 45 s intervals. **(a-c)** Speed (a), contact-class duration (b) and number of contacts (c). Violin plots show the distributions in a,c, with solid lines indicating medians and dotted lines indicating quartiles; individual values are plotted in b. Welch t-tests were used in a-c. **(d)** Distributions of mean observed contact-episode dwell time per NC iTreg. For display, values were normalized to the imaging-date-matched unpulsed mean and expressed as fold of Ag−. Bars show percentages of Treg tracks; dashed and solid curves show LOESS-smoothed binned percentages for unpulsed and antigen-pulsed cultures, respectively. Contact-class duration in b and episode dwell time in d are distinct summaries of tracked contacts. Experiments were repeated three times; the analysis in d used the subset with matched pulsed and unpulsed recordings from two imaging dates (*n* = 115 unpulsed and 120 pulsed Treg tracks). The exploratory two-sided Mann-Whitney U test in d used raw mean dwell times, with Benjamini-Hochberg adjustment across the three within-genotype comparisons (WT, KO and NC); adjusted *P* = 0.5635. ns, *P* ≥ 0.05; \*\**P* < 0.01; \*\*\*\**P* < 0.0001.

**Supplementary Figure 7.**
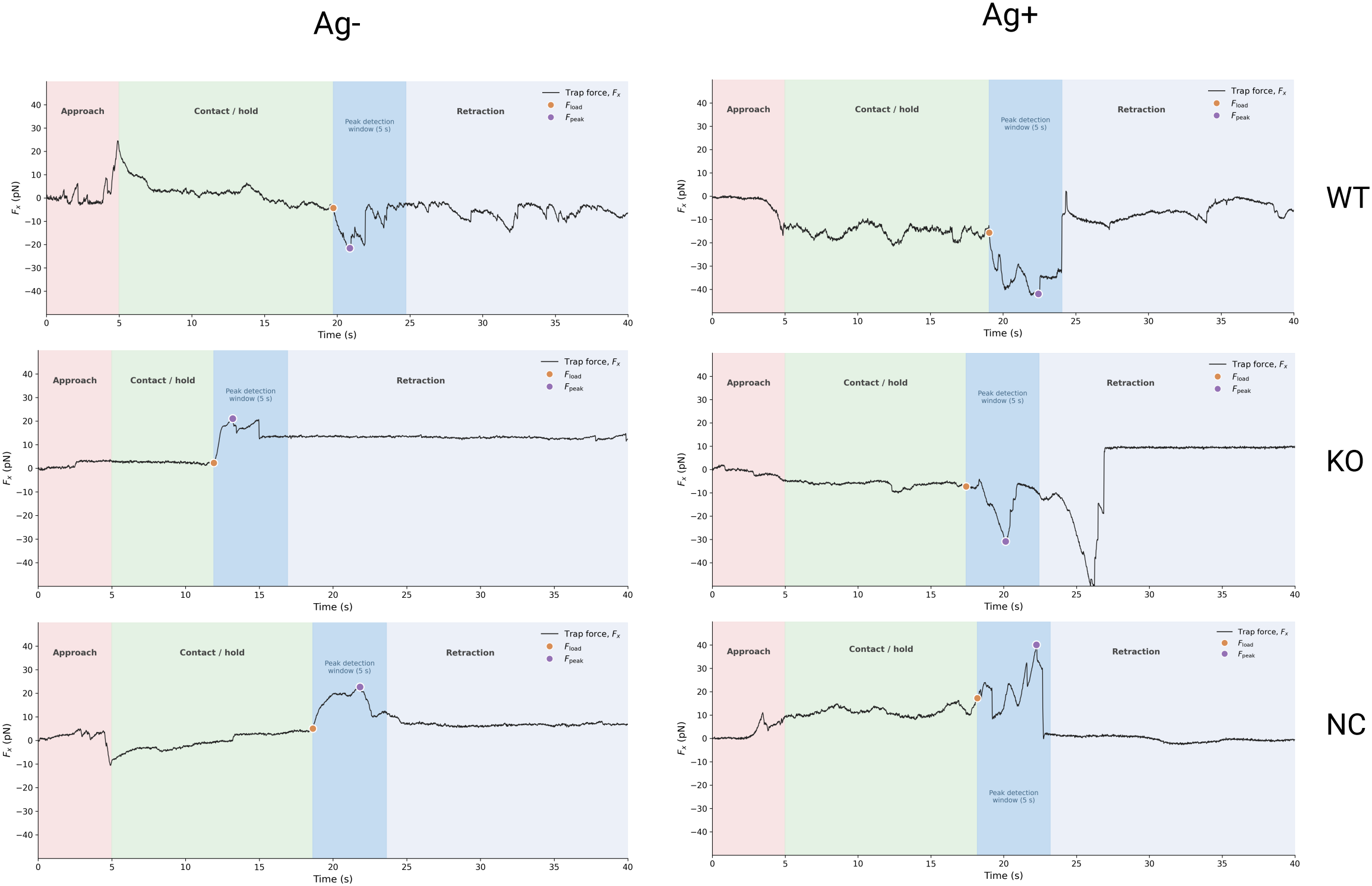
Representative force-time recordings from WT, LAG3-KO and NC Treg-DC pairs. Original optical-trap force traces are shown for WT (upper row), KO (middle row) and NC (lower row) OT-II iTregs interacting with unpulsed DCs (Ag−, left column) or OVA_323-339_-pulsed DCs (Ag+, right column). The black line is the measured force along the x axis (*F*_x_), expressed in piconewtons (pN). Shaded regions indicate approach, contact/hold and retraction; the blue interval marks the first 5 s of retraction used for peak detection. Orange points mark the force at retraction onset (*F*_load_), and purple points mark the selected force peak (*F*_peak_). Detachment-associated force increase was calculated as Δ*F* = |*F*_peak_ − *F*_load_|. Traces retain their measured sign; the absolute difference is used for the force comparisons in Figs. 4 and 7. The recordings illustrate the six genotype/antigen conditions examined in those experiments. Optical-trapping experiments were performed in at least two independent experiments. Supplementary Videos 5-8, 11 and 12 illustrate optical-trap measurements under the same six conditions.

## References

1. Qureshi, O. S. et al. Trans-endocytosis of CD80 and CD86: a molecular basis for the cell-extrinsic function of CTLA-4. Science 332, 600–603 (2011).

2. Akkaya, B. et al. Regulatory T cells mediate specific suppression by depleting peptide-MHC class II from dendritic cells. Nat. Immunol. 20, 218–231 (2019).

3. Levine, A. G., Arvey, A., Jin, W. & Rudensky, A. Y. Continuous requirement for the TCR in regulatory T cell function. Nat. Immunol. 15, 1070–1078 (2014).

4. Huang, C. T. et al. Role of LAG-3 in regulatory T cells. Immunity 21, 503–513 (2004).

5. Liang, B. et al. Regulatory T cells inhibit dendritic cells by lymphocyte activation gene-3 engagement of MHC class II. J. Immunol. 180, 5916–5926 (2008).

6. Zhang, Q., et al. LAG3 limits regulatory T cell proliferation and function in autoimmune diabetes. Sci. Immunol. 2, eaah4569 (2017).

7. Kim, D. et al. Inhibitory co-receptor Lag3 supports Foxp3+ regulatory T cell function by restraining Myc-dependent metabolic programming. Immunity 57, 2634–2650.e5 (2024).

8. Ming, Q. et al. LAG3 ectodomain structure reveals functional interfaces for ligand and antibody recognition. Nat. Immunol. 23, 1031–1041 (2022).

9. Ming, Q. et al. Structural basis for mouse LAG3 interactions with the MHC class II molecule I-Ab. Nat. Commun. 15, 7513 (2024).

10. Maruhashi, T. et al. LAG-3 inhibits the activation of CD4+ T cells that recognize stable pMHCII through its conformation-dependent recognition of pMHCII. Nat. Immunol. 19, 1415–1426 (2018).

11. Maruhashi, T. et al. Binding of LAG-3 to stable peptide-MHC class II limits T cell function and suppresses autoimmunity and anti-cancer immunity. Immunity 55, 912–924.e8 (2022).

12. Guy, C. et al. LAG3 associates with TCR-CD3 complexes and suppresses signaling by driving co-receptor-Lck dissociation. Nat. Immunol. 23, 757–767 (2022).

13. Du, J. et al. Proximity between LAG-3 and the T cell receptor guides suppression of T cell activation and autoimmunity. Cell 188, 4025–4042.e20 (2025).

14. Wakamatsu, E. et al. Indirect suppression of CD4 T cell activation through LAG-3-mediated trans-endocytosis of MHC class II. Cell Rep. 43, 114655 (2024).

15. Wang, Z. et al. LAG3-MHCII interaction induces a tight cell-cell interface at the immunological synapse. J. Immunol. 214, 2256–2269 (2025).

16. Zanin-Zhorov, A. et al. Protein kinase C-theta mediates negative feedback on regulatory T cell function. Science 328, 372–376 (2010).

17. Kong, K. F. et al. Protein kinase C-η controls CTLA-4-mediated regulatory T cell function. Nat. Immunol. 15, 465–472 (2014).

18. Liu, B., Chen, W., Evavold, B. D. & Zhu, C. Accumulation of dynamic catch bonds between TCR and agonist peptide-MHC triggers T cell signaling. Cell 157, 357–368 (2014).

19. Liu, Y. et al. DNA-based nanoparticle tension sensors reveal that T-cell receptors transmit defined pN forces to their antigens for enhanced fidelity. Proc. Natl Acad. Sci. USA 113, 5610–5615 (2016).

20. Li, N. et al. Metalloproteases regulate T-cell proliferation and effector function via LAG-3. EMBO J. 26, 494–504 (2007).

21. Andrews, L. P., et al. Resistance to PD1 blockade in the absence of metalloprotease-mediated LAG3 shedding. Sci. Immunol. 5, eabc2728 (2020).

22. Adam, K. et al. Cutting Edge: LAG3 Dimerization Is Required for TCR/CD3 Interaction and Inhibition of Antitumor Immunity. J. Immunol. 213, 7–13 (2024).

23. Silberstein, J. L. et al. Structural insights reveal interplay between LAG-3 homodimerization, ligand binding, and function. Proc. Natl Acad. Sci. USA 121, e2310866121 (2024).

24. Hashimoto-Tane, A. et al. Dissociation of LAG-3 inhibitory cluster from TCR microcluster by immune checkpoint blockade. Front. Immunol. 15, 1444424 (2024).

25. Glass, D. G., McAlinden, N., Millington, O. R. & Wright, A. J. A minimally invasive optical trapping system to understand cellular interactions at onset of an immune response. PLoS ONE 12, e0188581 (2017).

26. Chen, J. et al. Strong adhesion by regulatory T cells induces dendritic cell cytoskeletal polarization and contact-dependent lethargy. J. Exp. Med. 214, 327–338 (2017).

27. Wing, K. et al. CTLA-4 control over Foxp3+ regulatory T cell function. Science 322, 271–275 (2008).

28. Okazaki, T. et al. PD-1 and LAG-3 inhibitory co-receptors act synergistically to prevent autoimmunity in mice. J. Exp. Med. 208, 395–407 (2011).

29. Li, Z. et al. In vivo labeling reveals continuous trafficking of TCF-1⁺ T cells between tumor and lymphoid tissue. J. Exp. Med. 219, e20210749 (2022).

30. Jiang, Y. et al. Ligand-induced ubiquitination unleashes LAG3 immune checkpoint function by hindering membrane sequestration of signaling motifs. Cell 188, 2354–2371.e18 (2025).

31. Au-Yeung, B. B. et al. A genetically selective inhibitor demonstrates a function for the kinase Zap70 in regulatory T cells independent of its catalytic activity. Nat. Immunol. 11, 1085–1092 (2010).

32. Lippert, A. H. et al. Antibody agonists trigger immune receptor signaling through local exclusion of receptor-type protein tyrosine phosphatases. Immunity 57, 256–270.e10 (2024).

33. Angin, M., Brignone, C. & Triebel, F. A LAG-3-Specific Agonist Antibody for the Treatment of T Cell-Induced Autoimmune Diseases. J. Immunol. 204, 810–818 (2020).

34. Simpson, T. R. et al. Fc-dependent depletion of tumor-infiltrating regulatory T cells co-defines the efficacy of anti-CTLA-4 therapy against melanoma. J. Exp. Med. 210, 1695–1710 (2013).

35. Ellis, J. et al. Depletion of LAG-3+ T Cells Translated to Pharmacology and Improvement in Psoriasis Disease Activity: A Phase I Randomized Study of mAb GSK2831781. Clin. Pharmacol. Ther. 109, 1293–1303 (2021).

36. Vignali, P. D. A. et al. Hypoxia drives CD39-dependent suppressor function in exhausted T cells to limit antitumor immunity. Nat. Immunol. 24, 267–279 (2023).

37. Andrews, L. P. et al. LAG-3 and PD-1 synergize on CD8+ T cells to drive T cell exhaustion and hinder autocrine IFN-γ-dependent anti-tumor immunity. Cell 187, 4355–4372.e22 (2024).

38. Tawbi, H. A. et al. Relatlimab and Nivolumab versus Nivolumab in Untreated Advanced Melanoma. N. Engl. J. Med. 386, 24–34 (2022).

39. Reader, C. S. et al. The tetravalent, bispecific properties of FS118, an anti-LAG-3/PD-L1 antibody, mediate LAG-3 shedding from CD4+ and CD8+ tumor-infiltrating lymphocytes. Anticancer Drugs 36, 447–458 (2025).

40. Akkaya, B. et al. Ex-vivo iTreg differentiation revisited: Convenient alternatives to existing strategies. J. Immunol. Methods 441, 67–71 (2017).

41. Puaux, A. L. et al. A very rapid and simple assay based on trogocytosis to detect and measure specific T and B cell reactivity by flow cytometry. Eur. J. Immunol. 36, 779–788 (2006).

42. Akkaya, B., Kamenyeva, O., Kabat, J. & Kissinger, R. Visualizing the Dynamics of T Cell-Dendritic Cell Interactions in Intact Lymph Nodes by Multiphoton Confocal Microscopy. Methods Mol. Biol. 2304, 243–263 (2021).

43. Akkaya, M. et al. Toll-like receptor 9 antagonizes antibody affinity maturation. Nat. Immunol. 19, 255–266 (2018).

44. Akkaya, B. et al. A simple, versatile antibody-based barcoding method for flow cytometry. J. Immunol. 197, 2027–2038 (2016).

