## Supplementary Video Legends for "LAG3 couples regulatory T cell synapse mechanics to antigen-specific editing of dendritic cells"

### Supplementary Video 1

**WT 5CC7 iTregs acquire membrane from antigen-pulsed DCs.**

Confocal time-lapse recording corresponding to the WT row in Fig. 1a. WT iTregs were labeled with e450 (blue) and CD4–AF488 (green), and MCC-pulsed DCs were labeled with PKH-26 (red) and e670 (orange). Timestamps indicate elapsed time within the selected recording. Representative of experiments repeated three times. Scale bar, 7 μm.

### Supplementary Video 2

**LAG3-KO 5CC7 iTregs interact with antigen-pulsed DCs.**

Confocal time-lapse recording corresponding to the KO row in Fig. 1a. KO iTregs were labeled with e450 (blue) and CD4–AF488 (green), and MCC-pulsed DCs were labeled with PKH-26 (red) and e670 (orange). Timestamps indicate elapsed time within the selected recording. Representative of experiments repeated three times. Scale bar, 7 μm.

### Supplementary Video 3

**Three-dimensional imaging of WT Treg–DC contacts.**

Surface-reconstructed time-lapse recording of WT iTregs with cognate antigen-pulsed DCs, corresponding to the WT sequence in Fig. 2d. DCs are green, interacting Tregs are red and free Tregs are purple. Images were acquired at 45 s intervals. Representative of experiments repeated three times. Scale bar, 5 μm.

### Supplementary Video 4

**Three-dimensional imaging of LAG3-KO Treg–DC contacts.**

Surface-reconstructed time-lapse recording of KO iTregs with cognate antigen-pulsed DCs, corresponding to the KO sequence in Fig. 2d. DCs are green, interacting Tregs are red and free Tregs are purple. Images were acquired at 45 s intervals. Representative of experiments repeated three times. Scale bar, 5 μm.

### Supplementary Video 5

**Optical-trap measurement of a WT iTreg interacting with an unpulsed DC.**

Bright-field recording of an OT-II WT iTreg during approach, imposed contact and retraction from an unpulsed C57BL/6 DC. The recording illustrates the WT Ag− condition quantified in Fig. 4b. Approach and retraction velocities were 3 and 1 μm/s, respectively. Representative of optical-trapping experiments performed independently at least twice.

### Supplementary Video 6

**Optical-trap measurement of a WT iTreg interacting with an antigen-pulsed DC.**

Bright-field recording of an OT-II WT iTreg during approach, imposed contact and retraction from an $OVA_{323–339}$-pulsed C57BL/6 DC. The recording illustrates the WT Ag+ condition quantified in Fig. 4b. Approach and retraction velocities were 3 and 1 μm/s, respectively. Representative of optical-trapping experiments performed independently at least twice.

### Supplementary Video 7

**Optical-trap measurement of a LAG3-KO iTreg interacting with an unpulsed DC.**

Bright-field recording of an OT-II KO iTreg during approach, imposed contact and retraction from an unpulsed C57BL/6 DC. The recording illustrates the KO Ag− condition quantified in Fig. 4b. Approach and retraction velocities were 3 and 1 μm/s, respectively. Representative of optical-trapping experiments performed independently at least twice.

### Supplementary Video 8

**Optical-trap measurement of a LAG3-KO iTreg interacting with an antigen-pulsed DC.**

Bright-field recording of an OT-II KO iTreg during approach, imposed contact and retraction from an $OVA_{323–339}$-pulsed C57BL/6 DC. The recording illustrates the KO Ag+ condition quantified in Fig. 4b. Approach and retraction velocities were 3 and 1 μm/s, respectively. Representative of optical-trapping experiments performed independently at least twice.

### Supplementary Video 9

**Sustained interaction of an NC iTreg with an antigen-pulsed DC.**

Surface-reconstructed time-lapse recording corresponding to the sustained NC interaction in Fig. 6a. DCs are green, interacting Tregs are red and free Tregs are purple. Images were acquired at 45 s intervals; selected frames in Fig. 6a span the contact and subsequent separation. Representative of experiments repeated three times. Scale bar, 5 μm.

### Supplementary Video 10

**Transient interaction of an NC iTreg with an antigen-pulsed DC.**

Surface-reconstructed time-lapse recording corresponding to the transient NC interaction in Fig. 6b. DCs are green, interacting Tregs are red and free Tregs are purple; the trajectory indicates cell movement. Images were acquired at 45 s intervals. Representative of experiments repeated three times. Scale bar, 5 μm.

### Supplementary Video 11

**Optical-trap measurement of an NC iTreg interacting with an unpulsed DC.**

Bright-field recording of an OT-II NC iTreg during approach, imposed contact and retraction from an unpulsed C57BL/6 DC. The recording illustrates the NC Ag− condition quantified in Fig. 7a. Approach and retraction velocities were 3 and 1 μm/s, respectively. Representative of optical-trapping experiments performed independently at least twice.

### Supplementary Video 12

**Optical-trap measurement of an NC iTreg interacting with an antigen-pulsed DC.**

Bright-field recording of an OT-II NC iTreg during approach, imposed contact and retraction from an $OVA_{323–339}$-pulsed C57BL/6 DC. The recording illustrates the NC Ag+ condition quantified in Fig. 7a. Approach and retraction velocities were 3 and 1 μm/s, respectively. Representative of optical-trapping experiments performed independently at least twice.
